# A pre-cerebellar hub for spinal efference copies enables predictive control for rapid and precise forelimb movement

**DOI:** 10.64898/2026.11.29.770014

**Authors:** Kee Wui Huang, Elischa J. Sanders, Madelyn Peck, Bianca D. Frias, Agustin Letelier, Eiman Azim

## Abstract

The ability to move rapidly while maintaining accuracy requires continuous refinement of motor output. While sensory feedback is critical for assessing movement outcomes, delays inherent in sensorimotor pathways can lead to instabilities, necessitating faster forms of information about the state of the body for online control. The cerebellum is thought to mediate rapid movement corrections by using internal copies of motor commands to predict impending outcomes. The lateral reticular nucleus (LRN) is a brainstem structure that receives putative ascending internal copies from the spinal cord and conveys these signals to the cerebellum. However, little is known about the nature of the signals processed by the LRN and how it might contribute to coordinated movement. Here we show that LRN neurons encode features of forelimb kinematics before they are executed, and transient disruption of LRN activity impairs the smooth and rapid execution of reaching. These findings implicate the LRN in the predictive control of limb movement.

## INTRODUCTION

The successful execution of goal-directed movements is thought to rely on continuous online adjustments of motor output to refine trajectories towards the target^1,2^. While sensory pathways provide essential feedback for assessing movement outcomes, their inherent temporal delays create a major challenge for motor systems, given that rapid corrections cannot be effective if they rely on outdated information^3–5^. A possible solution to this problem is that internal copies of outgoing motor commands are used to predict movement outcomes before they occur, enabling rapid online adjustments when needed^3,6–10^.

Studies in several mammalian species have explored a class of propriospinal neurons (PNs) in the cervical spinal cord that provide a putative route for conveying copies of outgoing motor signals from the spinal cord to the cerebellum^11–20^. These PNs receive convergent input from descending motor command pathways and are characterized by bifurcated output: one branch projects to forelimb-innervating motor neurons, and the other projects rostrally to the lateral reticular nucleus (LRN), a major pre-cerebellar input^18–29^. These dual projections provide an anatomically plausible substrate for conveying efference copies of motor signals to the cerebellum. The molecular-genetic tractability of mice has provided support for this idea, demonstrating that cervical PNs are essential for smooth limb movements, and activation of their ascending inputs to the LRN can rapidly influence forelimb motor neuron activity, providing one potential means for continuous predictive control^20^. Moreover, the LRN receives inputs from a wide variety of spinal premotor interneuron classes, each with distinct contributions to limb movement^20,30–35^, suggesting that the LRN may serve as a pre-cerebellar hub for diverse spinal efference copy signals. However, the functional contributions of the LRN to dexterous limb movement remain unclear.

Recordings of LRN activity have largely been performed in anesthetized or decerebrate animals, where some neurons respond to sensory events or specific phases of movement^36–39^. Studies in infant rats found evidence for LRN encoding of the sensory feedback generated by muscle twitches during sleep^40^. However, no electrophysiological recordings of LRN neurons have been performed in behaving adult animals, likely due in part to the difficulty of achieving stable access to the caudal medulla during forelimb movement. Thus, what LRN neurons encode during volitional limb control remains unknown. Moreover, electrolytic and chemolytic LRN lesions in cats have shown evidence of gross motor deficits^41,42^, and more recent studies in rats that have ablated LRN neurons or attenuated their expression of vesicular glutamate transporters suggest that forelimb movements are affected by LRN perturbation^43,44^. However, the cerebellum is known to adapt quickly to disruption of its mossy fiber inputs^45,46^, suggesting that temporally precise and transient perturbation approaches might be needed to uncover specific motor deficits that arise when LRN signaling is lost.

Here, we leveraged molecular-genetic strategies in mice to selectively record and perturb the activity of LRN neurons during goal-directed forelimb movements. We found that LRN activity encodes diverse aspects of forelimb kinematics with timing that precedes movement execution, consistent with the proposed role of internal motor copies in predictive control. Moreover, while chronic ablation of LRN neurons did not clearly disrupt behavior, optogenetic silencing of LRN activity transiently produced slower, more fragmented reaching movements before mice adapted to the perturbation. Together, these findings support the idea that the LRN provides information about impending limb movements to the cerebellum to support online predictive control.

## RESULTS

### LRN neurons encode forelimb kinematics before movement execution

To achieve stable recordings of LRN neuronal activity during forelimb movement, we used custom-built optetrode microdrives to chronically implant tetrode bundles targeting the LRN in head-restrained mice (**Fig. 1A**). Recording sites were putatively identified as being in the LRN based on the presence of time-locked responses to trains of light pulses during each recording session in mice expressing an excitatory opsin in LRN neurons (**Fig. S1**, see Methods). We recorded the activity of 63 well-isolated single units while head-restrained mice performed cued, goal-directed reaches for water rewards (**Fig. 1B**). 17 joints on the ipsilateral forelimb were simultaneously tracked across multiple camera views to obtain 3D kinematics of the hand and proximal joints during reaching (**Fig. 1C,D**). LRN single units showed heterogeneous response profiles when their activity was aligned to the onset of hand movement (**Fig. 1E,F**), with 51/63 units showing significant modulation around movement onset (ZETA test^47^; see Methods). Response latencies relative to movement onset, estimated using the latenZy test^48^, showed 28/51 units with significant movement modulation before reach initiation (**Fig. 1G**).

**Figure 1.**
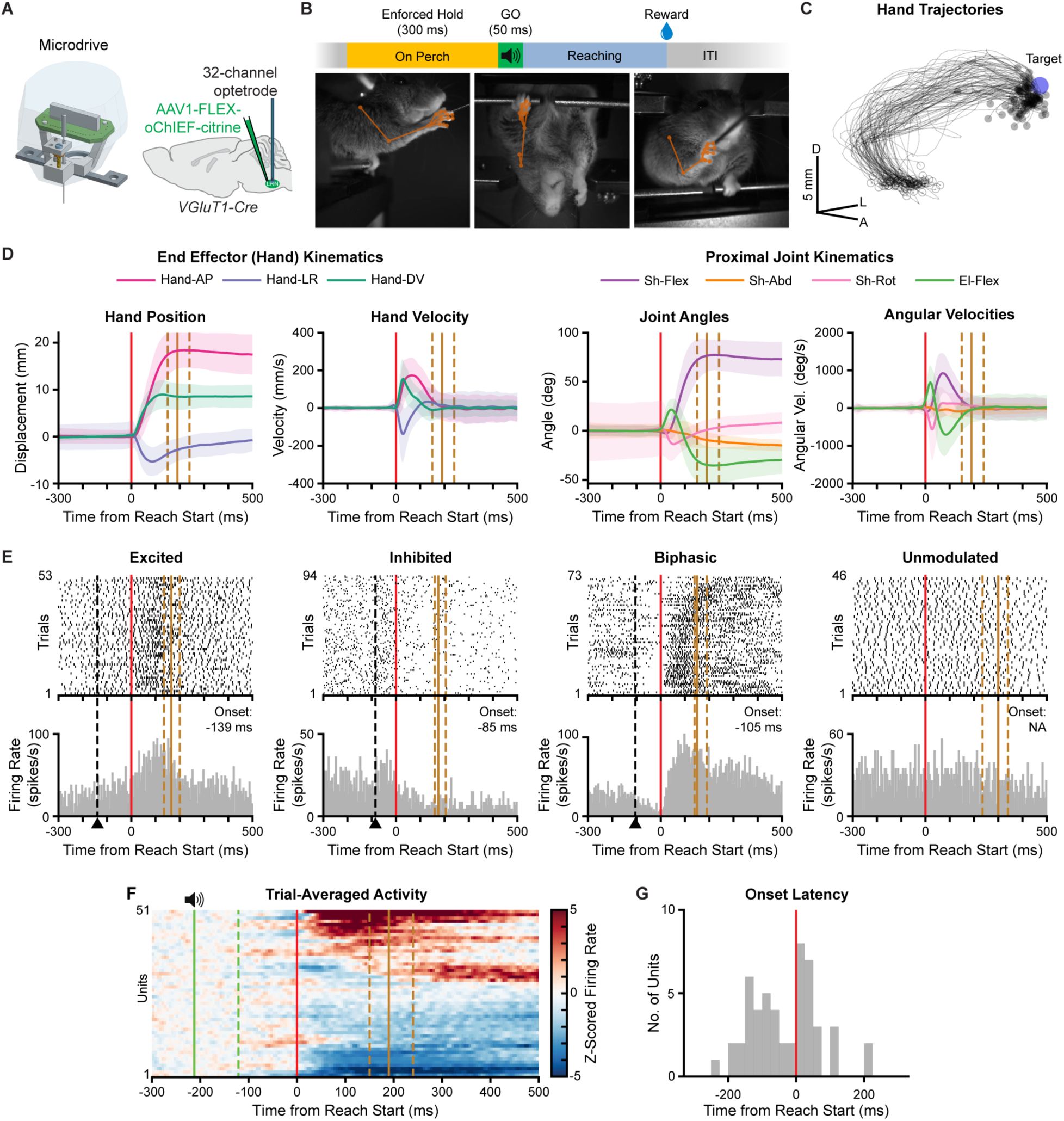
Relating LRN neuronal activity to forelimb kinematics during reaching. (A) Schematic of *in vivo* recording approach. AAV1-Syn-FLEX-oChIEF-mCitrine was injected into the LRN of VGluT1-Cre mice. 32-channel optetrodes on a custom-built microdrive were chronically implanted into the ventral brainstem targeting the LRN. (B) Task structure. Top: Reach trials were preceded by a 300 ms enforced hold period where pre-emptive movements were penalized by a timeout. Reach trials started with a 50 ms auditory Go cue signaling the start of a 1-2 s response window when the mice can reach to a spout for water reward. Bottom: Representative labeled frames tracking the distal and proximal forelimb from three different camera views of a mouse performing reaching. (C) 3D trajectories of hand position (3^rd^ digit knuckle) for all successful first reach attempts from a representative session in one mouse (86 trials). Open circles: starting position. Filled circles: ending position of the reach attempt. Blue filled circle: target position. D: dorsal. L: left. A: anterior. (D) Mean hand (left) and proximal joint (right) kinematics across trials aligned to the start of hand movement. Solid vertical red line: start of hand movement. Brown solid line: median reach duration. Brown dashed lines: 25^th^ and 75^th^ percentiles for reach duration. Shaded area: standard deviation. AP: antero-posterior. LR: left-right. DV: dorso-ventral. Sh: shoulder. El: elbow. Flex: flexion. Abd: abduction. Rot: rotation (E) Examples of different neural response profiles observed. Spike rasters (top) and peri-event time histograms (PETHs, bottom) are aligned to the onset of movement (red line). Black dashed line and arrowhead indicate the estimated response onset for each unit. Solid brown line: Median reach duration. Dashed brown lines: 25^th^ and 75^th^ percentiles for reach duration. (F) Heatmap of Z-scored trial-averaged activity of units with significant movement modulation (51/63 units, 3 mice) aligned to the start of movement (red line). Green solid line: median Go cue time. Green dashed line: 75^th^ percentile of Go cue time. Brown solid line: Median reach duration. Brown dashed lines: 25^th^ and 75^th^ percentiles for reach duration. (G) Histogram of response latencies for units that are significantly movement modulated (n = 51 units; mean = -33.7 ms; standard deviation = 99.3 ms; median = -34.5 ms; IQR = 150.8 ms). Also see **Figure S1**.

Prior studies examining the encoding of forelimb kinematics in various cerebellar inputs provide differing conclusions about the nature of kinematic representations. Recordings of mossy fibers in forelimb regions of the primate cerebellar cortex provided evidence for representations of single-joint kinematics^49^, while recordings in the pre-cerebellar external cuneate of anesthetized rats showed representations of whole arm (end effector) and multi-joint kinematics rather than single joints^50–52^. To evaluate the encoding of forelimb kinematic features that we quantified through our 3D tracking, we fit Poisson generalized linear models (GLMs) using ridge regression to predict the spike trains of each single LRN unit using kinematic regressors (**Fig. 2A**). To infer the timing of neural activity relative to kinematics, we included a lag on kinematic regressors relative to the spike trains. The best lag and ridge penalty for each model was found using a grid search in an inner loop of nested *k*-fold cross-validation (**Fig. 2B**). The full model with all regressors contained (i) end effector kinematics, (ii) proximal joint kinematics, and (iii) spike history regressors. Since many hand and joint kinematic variables showed strong correlations with each other (**Fig. S2**), we compared the performance of a variety of reduced models containing only hand or proximal joint kinematic regressors, each including spike history regressors, to assess hand- versus joint-based kinematic encoding in LRN activity (see Methods).

**Figure 2.**
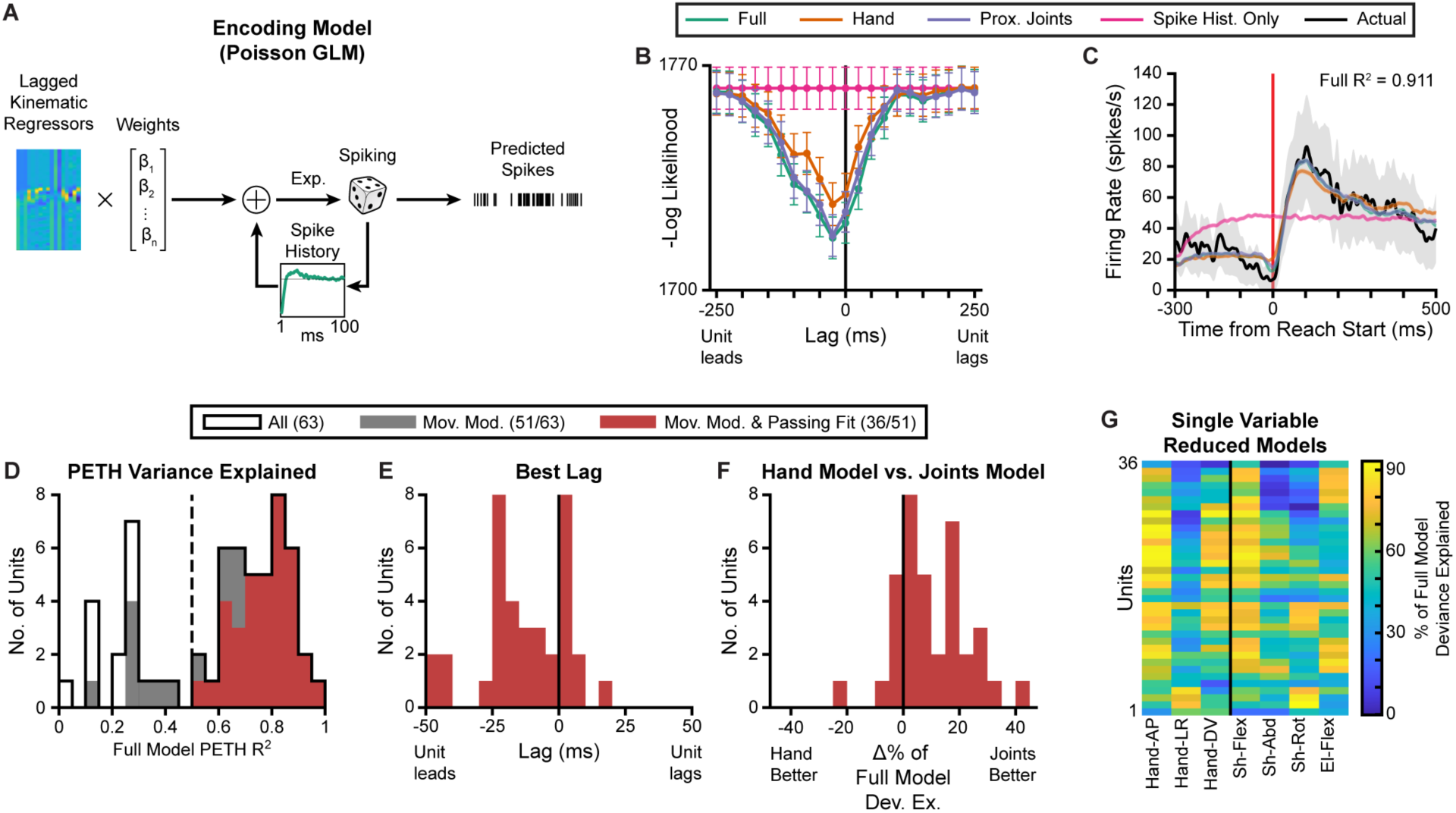
LRN activity encodes forelimb kinematics before movement execution. (A) Schematic of encoding model using Poisson GLMs. Models were fit using ridge regression, and the best lag for each unit was determined using nested cross-validation and applied to the kinematic regressors (see Methods). Models were evaluated by comparing the PETH obtained from spike predictions on held-out trials with the PETH from the actual observed spikes for each unit. (B) Negative log-likelihood (NLL) of different models fit for an example unit at different lags from one iteration of the outer loop of nested cross-validation (*k*_inner_ = 5; *k*_outer_ = 10). Solid lines indicate the mean NLL on the validation set across the inner folds for a given lag. Lower NLL values indicate better fits. The best lag for each outer fold was determined as the lag at the minimum mean NLL for the full model (-25 ms in this example), and the best lag for each unit was calculated as the mean of the best lag across the 10 outer-folds. Full model with all kinematic regressors (green) as well as reduced models with only hand regressors (orange), proximal joint regressors (purple), and “null” model with spike history alone (pink) are shown. In this example, the proximal joint model performs as well as the full model. Error bars: SEM over inner folds. (C) Comparison of the mean firing rate aligned to reach start for the example unit shown in (B) versus the predictions from the encoding models. Black: Mean unit firing rate from the actual recording. Shaded area: SEM. (D) Distribution of PETH R^2^ values across all units (*n* = 63 units). Units with a full model that had significantly higher deviance explained versus the spike history only model and PETH R^2^ ≥ 0.5 were considered to have passing fits. Red shaded bars indicate units that are movement modulated (gray, see Figure 1) that also have passing fits (*n* = 36 units; PETH R^2^ mean ± SD = 0.772 ± 0.104). (E) Distribution of best lags for movement modulated units with passing full model fits (*n* = 36 units; mean ± SD = -14.6 ± 16.3 ms). Negative lags indicate that the unit’s response precedes the actual change in the kinematic features encoded. 25/36 units had negative lags (mean ± SD = -22.2 ± 13.3 ms), and 11/36 units had positive lags (lag ≥ 0 ms; mean ± SD = 2.7 ± 6.1 ms). (F) Distribution of the difference in deviance explained by the hand versus proximal joints reduced models across movement modulated units with passing fits, expressed as a percentage of the deviance explained by the full model (*n* = 36 units; mean ± SD = 10.46 ± 13.00 %). Deviance explained is calculated as the improvement over the “null” model containing only spike history regressors (see Methods). (G) Heatmap comparing the performance of single variable reduced models across movement modulated units with passing fits, quantified as deviance explained by the reduced model as a percentage of the deviance explained by the full model containing all regressors. Also see **Figure S2** and **Figure S3**.

Comparing the performance of the full and reduced models to a “null” model containing only spike history regressors (**Fig. 2C**), we found that 36 of the 51 movement-modulated units had full models that performed significantly better than the “null” model (**Fig. 2D, Fig. S3**). Additionally, 26 of these 36 units had models best fit with negative lags, where unit activity was best predicted using kinematics occurring later in time (**Fig. 2E**). A comparison between reduced models containing either hand kinematics or proximal joint kinematics for these 36 units showed that proximal joint kinematics were moderately better at predicting the activity of most units compared to end effector kinematics (**Fig. 2F**). Additionally, comparisons across “single variable” reduced models containing only a single kinematic feature and its first derivative showed that the activity of some LRN units could be predicted from the kinematics of a single joint (**Fig. 2G**). Collectively, these results suggest that LRN neurons convey representations of diverse aspects of forelimb kinematics to the cerebellum. Moreover, the majority of these signals appear in advance of the actualized movement outcomes, consistent with the hypothesis that the LRN conveys internal motor copies that can be used by the cerebellum for rapid online predictive control.

### Acute LRN inactivation transiently impairs the smooth and rapid execution of forelimb movements

To evaluate the impact that loss of kinematic information from the LRN has on forelimb movement, we first used a viral strategy to specifically express the diphtheria toxin receptor (DTR) in LRN neurons of *VGluT1-Cre* mice for selective and timed ablation (**Fig. 3A**, **Fig. S4A-D**). To allow for within-animal comparison of pre- and post-ablation reaches, we used a Cre-dependent virus to specifically express DTR in the LRN bilaterally. Ablation was induced by systemic injection of diphtheria toxin (DT), resulting in ablation of over 90% of VGluT1-expressing LRN neurons (**Fig. S4E-G**) and no effect on other pre-cerebellar neurons (**Fig. 3B**). Mice were trained on a pellet reaching task, and reaches were recorded both before and 7 days after DT administration. Surprisingly, we found that bilateral LRN ablation did not have an effect on reach success rates or on the hand kinematic features we quantified (**Fig. 3C-H**).

**Figure 3.**
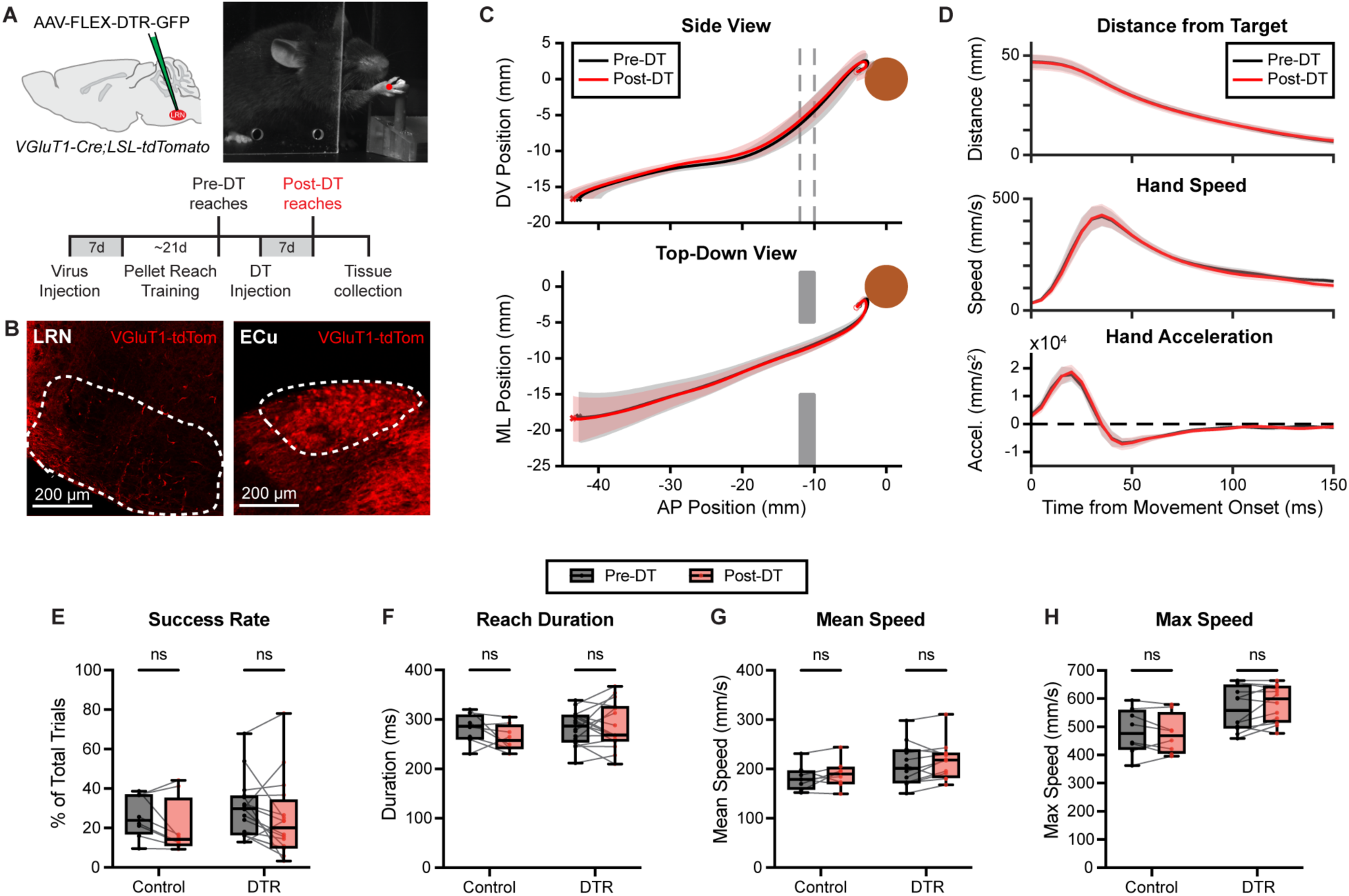
Chronic LRN ablation did not affect reaching. (A) Schematic of experimental design for chronic LRN ablation. A Cre-dependent AAV expressing DTR was injected into the LRN of *VGluT1-Cre;LSL-tdTomato* mice bilaterally. After recovery from surgery, mice were trained on a pellet reaching task, where freely moving mice reach through a slot in an acrylic box to grab a food pellet (ø 3 mm) placed on a pedestal approximately 10 mm outside of the box. Reaches were recorded before DT administration and 7 days after DT administration. (B) Histological validation of selective LRN ablation. The LRN of ablated mice was devoid of VGluT1-expressing cells, marked using a Cre-dependent tdTomato reporter (red), while the VGluT1-expressing external cuneate nucleus (ECu) was unaffected by DT administration. (C) Side (*top*) and top-down (*bottom*) views of the mean hand trajectories for Pre-DT (black) versus Post-DT (red) reaches across DTR mice. Gray dashed lines indicate the slot position in the side view, and gray bars denote the walls of the acrylic box in the top-down view. Shaded area: bootstrapped 95% confidence interval. (D) Mean distance of the hand from the target (top), speed (middle), and acceleration (bottom) aligned to movement onset comparing Pre-DT (black) and Post-DT (red) reaches. Shaded area: bootstrapped 95% confidence interval. (E-H) Box plots for task performance and kinematic metrics. Light gray lines show paired Pre-DT and Post-DT means from individual mice (*n* = 8 Control, 16 DTR). Two-way repeated measures ANOVA with Šídák’s multiple comparisons test: ns: not significant, *P* > 0.05. Also see **Figure S4**.

Due to the chronic nature of the perturbation, we hypothesized that compensatory mechanisms could have obscured the effects of LRN loss-of-function. To transiently perturb LRN neurons, we used the inhibitory opsin GtACR1^53,54^ for acute and reversible silencing of LRN activity during reaching (**Fig. 4A**). Soma-localized GtACR1 was expressed genetically in *VGluT1-Cre* mice, and 470 nm light was delivered using a fiber optic implanted over the LRN ipsilateral to the forelimb used for the reaching task (**Fig. S5A**). Photostimulation effectively silenced the activity of the majority of LRN neurons, assessed through *in vivo* recordings in anesthetized mice (**Fig. 4, Fig. S5B-C**). During the reaching task, we applied photoinhibition in a pseudorandomized order on 20% of trials for the full duration of the reach (**Fig. S5D**). Acute LRN silencing had no effect on reach success rates (**Fig. 4C**) but caused an increase in reach duration (**Fig. 4D, Video S1**), which was accompanied by a decrease in the mean hand speed (**Fig. 4E**) and an increase in the variability of reach trajectories (**Fig. 4F**). However, the maximum hand speed was not affected (**Fig. 4G**), suggesting that the reduction in mean hand speed was likely due to deficits specific to certain phases of the movement and not an overall impairment in the capacity to generate motor output. Correspondingly, we found that hand speed was significantly reduced in the middle of the reach, just prior to the aperture in the box that the hand must pass through on its path toward the target (**Fig. 4H**). This reduction in hand speed was accompanied by an increase in the number of submovements made during light-on trials (**Fig. 4I-K**), indicating that LRN silencing resulted in increased fragmentation of goal-directed movement.

**Figure 4.**
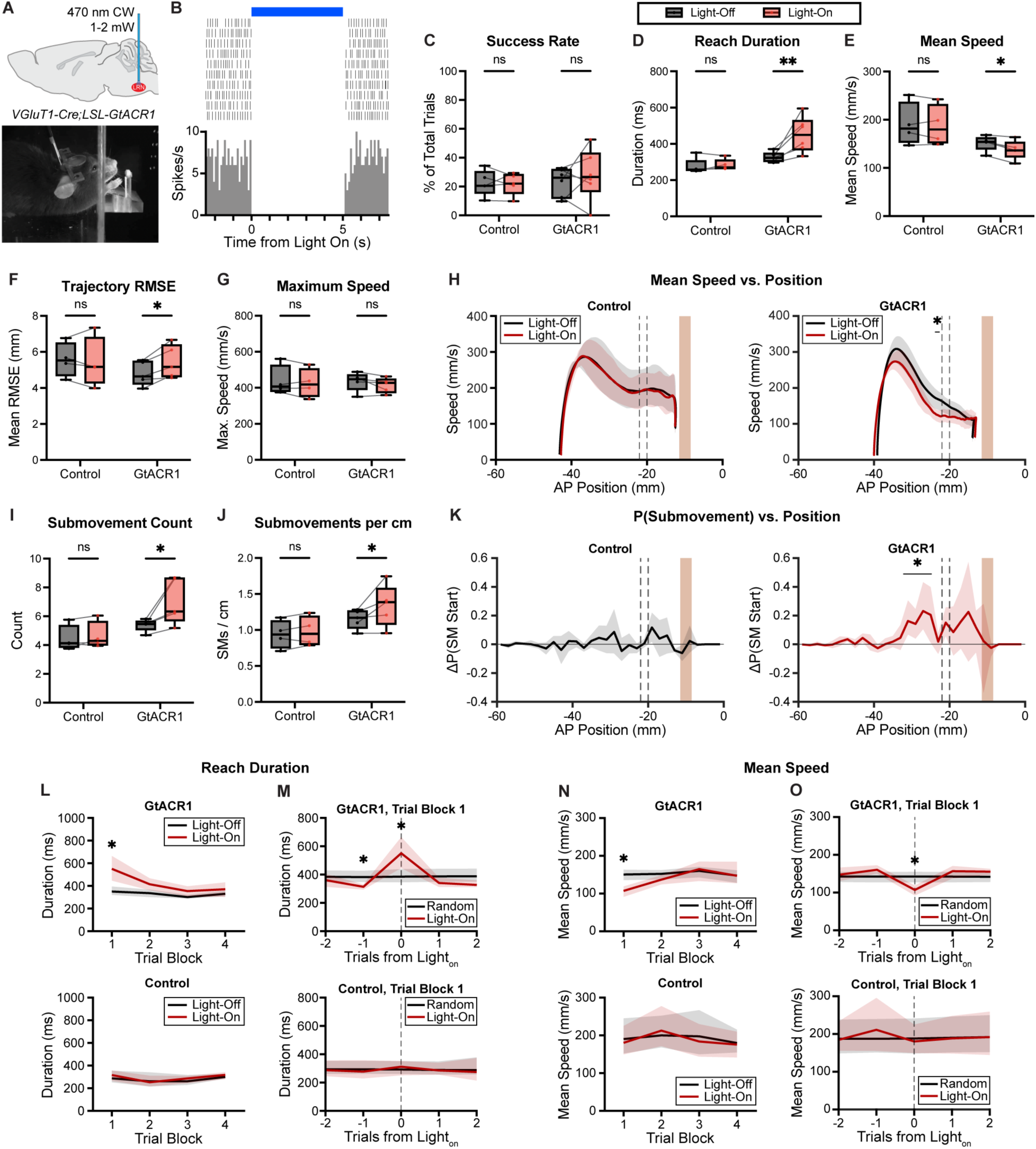
Acute LRN inactivation impaired the smooth and rapid execution of forelimb movement. (A) Schematic of strategy for acute LRN inactivation during reaching in *VGluT1-Cre;LSL-GtACR1* mice. (B) Spike rasters and PETH for a representative LRN unit showing rapid and reversible silencing of activity in an anesthetized mouse. Blue bar: 470 nm photostimulation, 1.5 mW constant power, 5 s duration. (C-G, I, J) Box plots for reach performance and kinematic metrics. Reach duration was significantly increased and accompanied by increased mean reach trajectory RMSE, decreased mean hand speed, and increased submovement count and density (per cm). Individual data points show the mean across trials for each mouse, and gray lines show the paired Light-Off and Light-On means from each mouse (*n* = 4 Control, 5 GtACR1). Two-way repeated measures ANOVA with Šídák’s multiple comparisons test: * *P* < 0.05; ** *P* < 0.01; ns: not significant. (H) Mean hand speed profiles as a function of outward (AP) hand position on Light-On (red) versus Light-Off (black) trials for Control (left) and GtACR1 (right) mice. AP position of the hand is relative to a fixed physical reference point 20 mm outside of the box. Gray dashed lines indicate the position of the box opening (wall thickness = 2 mm). Brown box indicates the AP position and width of the pellet. Shaded area: bootstrapped 95% confidence intervals. * Bootstrap *P* < 0.05. (K) Mean difference in the probability (P) of a submovement (SM) occurring (Light-On – Light-Off) as a function of hand AP position. Gray dashed lines indicate the position of the box opening. Brown box indicates the AP position and width of the pellet. Shaded area: bootstrapped 95% confidence intervals. * P < 0.05. (L, N) Mean reach duration (L) and mean hand speed (N) on Light-On (red) versus Light-Off (black) trials over consecutive trial blocks (50 trials per block). Top: GtACR1. Bottom: Control. Shaded area: bootstrapped 95% confidence interval. * Bootstrap *P* < 0.05. (M, O) Mean reach duration (M) and mean hand speed (O) on trials preceding (negative) or following (positive) a Light-On trial (red) or an equal number of randomly drawn trials (black). All trials are from the first trial block. Top: GtACR1. Bottom: Control. Shaded area: bootstrapped 95% confidence interval. * Bootstrap *P* < 0.05. Also see **Figures S5-S8** and **Video S1**.

We hypothesized that the decrease in movement speed and increase in submovements could be a consequence of at least two potential underlying effects: 1) impairments in inter-joint coordination, similar to deficits observed in patients with cerebellar dysfunction who reach at lower speeds to reduce interaction torques between the shoulder and elbow^55,56^; or 2) an increase in uncertainty in state estimation resulting in slower and more variable movements^57–60^. Analysis of shoulder and elbow coordination showed no significant differences between light-on and light-off trials (**Fig. S6**). To explore further, we performed a detailed comparison of hand and joint kinematics at the level of submovements, separating the first and last submovements from intermediate submovements to account for differences in shoulder and elbow kinematics in different phases of reaching (**Fig. S7**). Shoulder-elbow coordination was not affected by LRN inactivation at any phase of the reach (**Fig. S7C,D**), whereas hand speed on intermediate submovements was significantly decreased (**Fig. S7E**). Moreover, the direction of intermediate submovements was more varied on light-on trials, with a higher occurrence of submovements moving in a direction away from the target (**Fig. S7F**). These results suggest that the kinematic effects of LRN inactivation were unlikely to be a result of impairments in the coordination of proximal arm joints and instead favor the hypothesis that the reduction in movement speed results from disrupted state estimation affecting online corrections.

The fact that chronic LRN ablation did not disrupt reaching kinematics while acute silencing did suggests a capacity for the cerebellum to adapt to perturbation of its inputs. To explore this idea, we compared the effects of acute optogenetic LRN silencing that occurred in earlier versus later trials by quantifying the difference between light-on and light-off trials across chronologically ordered blocks of trials (**Fig. S8**). We found that the effects of LRN silencing were largest within the first block and gradually decreased within 1-2 trial blocks (10-20 photoinhibition trials) (**Fig. 4L,N**), indicating gradual adaptation to LRN perturbation. Additionally, acute LRN silencing did not appear to influence light-off trials immediately following the photoinhibition (**Fig. 4M,O**). These results support the idea that compensatory mechanisms in the cerebellum can overcome partial loss of mossy fiber signaling to restore predictive control.

## DISCUSSION

To determine the nature of forelimb representations in the LRN and its role in mediating smooth and precise movement, we performed *in vivo* electrophysiological recordings and perturbation of LRN activity during goal-directed reaching in adult mice. We found diverse representations of forelimb kinematics that anticipated the ensuing movement execution. While chronic LRN ablation produced no clear effect on movement, acute silencing of LRN neurons disrupted the speed and submovement structure of reaching. These findings are consistent with a role for the LRN in transmitting motor copies of impending limb kinematics to the cerebellum, with loss of these signals disrupting smooth, predictive limb control.

There are several key differences between the effects of LRN inactivation and the effects of disrupting downstream cerebellar circuits that allude to the robustness of cerebellar computations. Most notably, we found that mice were able to adapt to both chronic and acute loss of information from the LRN, in contrast to the persistent motor deficits observed in patients who have suffered from cerebellar damage or disease^55,56^. Moreover, the changes in reach kinematics that we observed with acute LRN inactivation did not recapitulate some of the observed effects on joint coordination seen in cerebellar ataxia, suggesting that many aspects of movement control remained intact after LRN perturbation. One factor that may account for the ability of downstream cerebellar circuits to compensate for the loss of LRN inputs is the presence of other mossy fiber pathways that convey related information about ongoing limb movement. While the LRN is a major hub for conveying internal copy information from the cervical spinal cord to the cerebellum, proprioceptive and descending signals are also carried by pre-cerebellar neurons of the external cuneate nucleus^50–52,61^ and pontine nuclei^45,62,63^, respectively, in addition to direct spinocerebellar inputs from the central cervical nucleus and rostral spinocerebellar tract^64,65^. Since both acute and chronic LRN perturbations were performed in adult mice after maturation of the cerebellar circuits and learning of putative internal models, information conveyed by these other inputs to the cerebellar cortex may be sufficient for producing nominal state predictions. Moreover, plasticity in cerebellar circuits may gradually filter out the acute effects of losing LRN input and result in the adaptation of reaching to the perturbation. Consistent with this hypothesis, previous studies performing acute perturbation of either the pontine nuclei^45^ or mossy fibers in the cerebellar cortex^46^ also led to modest impairments in movement execution with rapid adaptation over the course of several trials, similar to the adaptation effects that we observed. Thus, receiving a diversity of copy and sensory inputs likely contributes to the resilience of the cerebellum in the face of losing any specific input channel.

The adaptation to loss of LRN information that we observed raises an important question about the function of the LRN: what is the advantage of having the LRN as a pre-cerebellar nucleus if there are alternative routes for conveying movement-related information to the cerebellum? Previous electrophysiological recordings of LRN neurons in anesthetized preparations provided evidence for a model where the LRN integrates convergent input from different spinal pathways, which may be used for representing timing information for coordination and sequencing of distinct phases of movement^29,34,39^. However, the responses of LRN neurons that we observed during reaching do not appear consistent with a code for the timing of different phases of movement or submovements. Instead, LRN neurons appear to form clustered representations of future forelimb joint kinematics, with the activity of some LRN neurons closely resembling the kinematics of single joints or combinations of several joints. Theoretical and computational studies of pre-cerebellar nuclei and similar “bottleneck” nodes in analogous circuits suggest that the convergence of spinal information in the LRN and the clustered nature of LRN representations may facilitate cerebellar-dependent learning by performing optimal compression before expansion into the granule cell layer^66^, and also potentially provide some robustness to noise in inputs with redundant information. We speculate that LRN perturbation might lead to more pronounced deficits in tasks requiring cerebellar-dependent motor adaptation or recovery from disruption of neural activity and dynamics in the spinal cord.

The nature of the kinematic representations that we identified in our LRN recordings have potential implications for understanding how limb movement is represented in the spinal pre-motor network. LRN activity appears more consistent with a joint-based representation of forelimb kinematics, in contrast to the dorsal spinocerebellar tract and external cuneate that have been suggested to encode end effector kinematics^50–52,61^. We speculate that this is suggestive of different transformations occurring at distinct stages of sensorimotor integration in the spinal cord. Joint-level representations in the LRN may be indicative of transformations resembling an inverse kinematics model in the pre-motor spinal network that integrates sensory information and motor commands in end effector kinematic space^5,67,68^, and then transforms these signals into joint-level representations that are closer to the muscle-level representations in the final output layer of the motor neurons. Future studies performing recordings of the spinal cord in awake behaving animals will be needed for further insights into the nature of these representations and their eventual transformation into muscle recruitment and limb movement.

## RESOURCE AVAILABILITY

### Lead Contact

Eiman Azim.

### Materials Availability

No new reagents were developed in this study. CAD design files for the custom microdrives are available upon request from the lead contact.

### Data and Code Availability

Data and code are available upon request from the lead contact.

## ACKNOWLEDGEMENTS

We thank A. Bhegade, J. Lee, L. Ngo, N. Nono, P. Nguyen, Y. Satapathy, Z. Sarafis, D. Siagian, B. Spence, Y. Sun, G. Tan, J. Taniguchi, M. Wang, R. Yusufi, and E. Zhao for technical assistance, and members of the Azim lab for helpful discussions and feedback. This work was supported by funding from the NIH (R01 NS111479, R00 NS088193, DP2 NS105555, U19 NS112959, F31 NS115477, F32 NS120998), a Salk Alumni Fellowship Award, The Searle Scholars Program, The Pew Charitable Trusts, The McKnight Foundation, a Bert and Ethel Aginsky Research Scholar Award, the McKnight Matthew Pecot Fellowship, a UC San Diego URS Eureka! For Biological Sciences Award, the McNair Scholars Program, and the Callahan Foundation. This work was also supported by the Waitt Advanced Biophotonics Core Facility of the Salk Institute (RRID:SCR_014838) with funding from NIH-NCI CCSG P30 CA014195, NIH-NIA San Diego Nathan Shock Center P30 AG068635, the Waitt Foundation, and The Henry L. Guenther Foundation, Core personnel: Daniela Boassa, Sammy Weiser-Novak (through June 2025), Elsie Quansah, Chynna Bowman; the GT3 Core Facility of the Salk Institute (RRID:SCR_014847) with funding from NIH-NCI CCSG P30 CA014195 and the NIH-NINDS award U24 NS140479, Core personnel: John Naughton, John Marlett, Barbara Miller, Nien Hoong; and the Machine Shop of the Salk Institute, Facility personnel: Steve Barry, Eric Foppen.

## AUTHOR CONTRIBUTIONS

KWH: Conceptualization, Methodology, Software, Formal Analysis, Investigation, Resources, Data Curation, Visualization, Supervision, Project Administration, Writing – Original Draft Preparation, Funding Acquisition

EJS: Conceptualization, Methodology, Validation, Formal Analysis, Investigation, Visualization, Writing – Original Draft Preparation, Funding Acquisition

BF: Investigation, Formal Analysis, Visualization MP: Investigation, Formal Analysis, Visualization

AL: Investigation, Formal Analysis

EA: Conceptualization, Methodology, Resources, Supervision, Project Administration, Writing – Original Draft Preparation, Funding Acquisition

## DECLARATION OF GENERATIVE AI AND AI-ASSISTED TECHNOLOGIES

Generative AI and AI-assisted technologies were not used in preparing the manuscript.

## METHODS

### Mice

The following mouse strains/lines were used in this study: C57BL/6J (The Jackson Laboratory, Stock # 000664), *Slc17a7-IRES-Cre*^69^ (Hantman Lab, Janelia Research Campus), *Rosa26-LSL-tdTomato*^70^ (Ai14; B6.Cg-Gt(ROSA)26Sortm14(CAG-tdTomato)Hze/J, The Jackson Laboratory, Stock #007908), *Rosa26-LNL-GtACR1-FusionRed*^54^ (B6.129S6-Gt(ROSA)26Sor^tm3Ksvo^/J, The Jackson Laboratory, Stock #033089). All experiments were performed in adult mice (20–52 weeks old). Animals were kept on a 12:12 regular light/dark cycle under standard housing conditions, or on a reversed 12:12 light/dark cycle when undergoing behavioral training and testing. All procedures were performed in accordance with protocols approved by the Salk Institute for Biological Studies Standing Committee on Animal Care following guidelines described in the U.S. National Institutes of Health Guide for the Care and Use of Laboratory Animals.

### Viruses

The following adeno associated viruses (AAVs) were used, with serotypes, sources, and titers indicated: AAV8-FLEX-DTR-GFP^20^ (Salk Vector Core; 6.0 × 10^12^ GC/mL; Addgene plasmid #124364); AAV1-CAG-FLEX-EGFP (Penn Vector Core; 2.96 × 10^12^ GC/mL; Addgene plasmid #51502); AAV1-CAG-Flex-tdTomato-WPRE (Penn Vector Core 3.00 × 10^12^ GC/mL; Addgene plasmid #51503); AAV5-hSyn-DIO-oChIEF-citrine (Salk Vector Core; 1.5 × 10^12^ GC/mL; Addgene plasmid #50974); scAAV_retro_-hSyn-H2B:EGFP (Salk Vector Core; 1 × 10^13^ GC/mL; plasmid was a gift from the Pfaff Lab, Salk Institute). Virus aliquots were stored at -80 °C and diluted in sterile saline to the concentrations specified.

### Stereotaxic surgeries

Surgical procedures performed on adult mice were carried out under isoflurane anesthesia (1-3% v/v). The surgical site was shaved and cleaned with betadine and isopropyl alcohol, and animals were given subcutaneous injections of carprofen (5 mg/kg) and bupivacaine (2 mg/kg). Throughout all surgical procedures, animals were kept on a heating pad to maintain body temperature and eye lubricant was applied. Viral injections were performed using pulled glass capillaries and a Nanoject III (Drummond Scientific) mounted to a stereotaxic manipulator. For LRN ablation experiments, animals were placed in a stereotaxic frame equipped with custom-made ear bars to allow the head to be dorsiflexed 30° from horizontal. From this position, an incision was made at the back of the head, and the skin and overlying muscles were retracted to expose obex. Coordinates were determined relative to obex with dorso-ventral coordinates measured relative to the surface of the brainstem, and the dura was pierced with a 30½ gauge syringe to facilitate insertion of the glass capillary. 12 sites (6 per hemisphere) were injected with 150 nL of virus each: 1) ±1 mm lateral, 0.2 mm caudal, 2 mm ventral; 2) ±1 mm lateral, 0.4 mm caudal, 2 mm ventral; 3) ±1 mm lateral, 0.6 mm caudal, 2 mm ventral; 4) ±1.4 mm lateral, 0.2 mm caudal, 2 mm ventral; 5) ±1.4 mm lateral, 0.4 mm caudal, 2mm ventral; 6) ±1.4 mm lateral, 0.6 mm caudal, 2 mm ventral.

For retrograde tracing experiments, animals were placed in a stereotaxic frame in a flat skull position with Bregma and Lambda level to the horizontal plane. Coordinates were determined relative to Bregma. Craniotomies were made over the right cerebellar hemisphere and scAAV_retro_-hSyn-H2B:EGFP was injected into lobule V and lobule simplex of the anterior cerebellar cortex at the following coordinates: 1) +0.5 mm lateral, –6.2 mm caudal, -1.8 mm ventral; 2) +0.5 mm lateral, –6.2 mm caudal, -0.9 mm ventral; 3) +1.7 mm lateral, –6.2 mm caudal, -1.6 mm ventral; 4) +1.7 mm lateral, –6.2 mm caudal, -0.8 mm ventral. 100 nL of the virus suspension was injected at each site. Tissue was collected for histology 4 weeks after the injections.

For optogenetic experiments, animals were placed in a stereotaxic frame in a flat skull position with Bregma and Lambda level to the horizontal plane. Coordinates were determined relative to the occipital ridge, and a small craniotomy was made with a dental drill in the skull overlying the implant site. The coordinates used were 1.2 mm lateral on the side (ipsilateral to the forelimb used for reaching), 0.2 mm caudal, and 5.2 mm ventral. Headplate implantation was performed using the same flat skull orientation but leaving the skull intact. All viruses were injected at a rate of 1-3 nL/sec. Following all surgical procedures, overlying muscle layers and skin were sutured (6-0 black braided silk, Ethicon), animals were given a subcutaneous injection of buprenex-SR (1 mg/kg) and were allowed to recover on a heating pad. All postoperative animals were housed individually until the end of the experiment.

For optetrode experiments, animals were placed in a stereotaxic frame in a flat skull position. Headplates were secured to the skull with UV-curing dental cement (Tetric EvoFlow). A craniotomy was made was made 0.5 mm lateral, and 1.5 mm caudal from Bregma using a frame mounted drill (Kopf 1911 stereotaxic drill). A ground screw was then placed into the exposed brain parenchyma. A stainless-steel wire (AM systems) was then looped over the ground screw and attached to ground and reference pins of the EIB. A thin layer of silver paint (GC Electronics) was applied on the wire and ground screw interface to improve contact. Viral injections were performed using pulled glass capillaries and a Nanoject III (Drummond Scientific) mounted to a stereotaxic manipulator. A skin incision was made at the top of the head, coordinates were determined relative to the occipital ridge, and a small craniotomy was made with a dental drill in the skull overlying the injection and implant site. The coordinates used were 1.2 mm lateral, 0.2 mm caudal, and 5.8 mm ventral. Before optetrode implantation, AAV5-hsyn-DIO-oChIEF-citrine was injected at the above coordinates. The virus was injected at a rate of 1-3 nL/sec. Following AAV5-DIO-oChIEF injection, the optetrode was implanted. The optetrode was held with stereotaxic cannula holder (Doric Lenses) and placed at the same site of viral injection. The optetrode was then lowered to a depth of 5.5 mm ventral to the pial surface. Following all surgical procedures, overlying muscle layers and skin were sutured (6-0 black braided silk, Ethicon), and animals were given a subcutaneous injection of Buprenex-SR (1 mg/kg) and allowed to recover on a heating pad. All postoperative animals were housed individually until the end of the experiment.

### Histology

Animals were perfused with 10 mL cold PBS and 20-25 mL cold 4% paraformaldehyde (PFA) in 0.1 M phosphate buffer. Brains were removed and postfixed overnight at 4 °C in 4% PFA in 0.1 M phosphate buffer. Tissues were then transferred to a 30% sucrose solution for a minimum of 48 hours before being sectioned on a freezing microtome at 50 μm thickness. In most cases, native fluorescence was amplified by immunohistochemistry. Following primary antibody incubation, sections were washed 3-5 times in PBS and incubated overnight at 4 °C with conjugated secondary antibodies at the concentrations listed above. When staining sections with NeuroTrace, tissue was incubated for 60 min. Sections were then washed 5 times in PBS, mounted onto glass slides, and cover slipped with Mowiol mounting media (Cold Spring Harbor Protocols) or Vectashield (Vector Laboratories). Processed sections were imaged on a confocal microscope (Zeiss LSM 700; various magnifications). A motorized stage was used to facilitate the creation of montage images and z-axis image stacks. Images were post-processed in Fiji/ImageJ.

The following primary antibodies were used: goat anti-GFP (used for EGFP; 1:1000; Abcam, ab6673); rabbit Living Colors anti-DsRed (used for mCherry, tdTomato; 1:1000; Takara Bio, 632496); rabbit anti-tRFP (used for FusionRed; 1:1000; Evrogen, AB233); mouse anti-NeuN (1:500; Millipore Sigma, AB153-I). The following conjugated secondary antibodies were used at a concentration of 1:1000: donkey anti-goat-488 (Jackson ImmunoResearch Laboratories, 705-545-147); donkey anti-rabbit-568 (Thermo Fisher Scientific, A10042); donkey anti-mouse-647 (Jackson ImmunoResearch Laboratories, 715-607-003); NeuroTrace 640/660 (1:100; Thermo Fisher Scientific, N21483) was used as a Nissl stain.

### Head-fixed water reaching

The head-fixed water reaching task was based on a published study describing the behavior^71^. The behavioral system was controlled using a Teensy 3.2 microcontroller running a custom-written finite state machine. After at least one week of recovery from optetrode surgery, mice were placed on water deprivation to reach a target weight of 80% of their ad lib body weight. Mice were then placed in a head-restraint caddy for acclimation. Acclimation lasted 3-5 days, and the spout was placed within licking distance of the mouth slightly offset to the right side of the body to encourage the mouse to reach with its right forelimb. During acclimation to head-fixation, mice were initially given water at a rate of 200 μL/minute for 5 minutes. Following acclimation, the time on the frame and time between rewards increased by 2 mins every day to encourage mice to reach for a water spout. Mice were manually rewarded every time they touched the spout spontaneously, and whisker stimulation was used to encourage reaching. Once the mice learned to reach for the spout, the spout was placed out of the tongue’s reach but within range of the arm to grab the water, and the mice were trained on the full trial structure (**Fig. 1B**). Trials were preceded with a 300 ms enforced hold duration, during which the right hand had to maintain contact with a metal perch sensed with a custom-built electrical touch sensor. Premature movements resulting in a break in perch contact were penalized by a timeout and restarting the inter-trial interval (ITI). Successful holds were followed by a 50 ms 6 kHz tone signaling the start of a 1-2 s response window. Spout contacts were detected with an electrical touch sensor. Reaches resulting in a spout contact occurring within the response window were rewarded with a droplet of water (5-10 µL), whereas spout contacts outside of the response window were unrewarded. The ITI began after either the end of the response window or on reward delivery, and the ITI duration was drawn from a truncated exponential distribution between 2-5 s. Mice were trained until they could perform 100 cued reaches in less than 20 minutes before recordings began.

Videos were captured continuously over the course of each session with three high-speed cameras (Basler acA720-520um) at 200 frames per/second and a resolution of 512 px x 512 px using the Basler Pylon Camera Software Suite (v7.2.1). Frame acquisition was software triggered and synchronized across cameras via GPIO connections. The camera frame trigger signal, laser modulation signals from a pulse generator (Pulse Pal v2, SanWorks), and other behavioral event signals from the microcontroller (perch contact, Go cue tone, spout contact, water solenoid opening) were recorded in the OpenEphys acquisition system though the OpenEphys GUI. Raw video data was converted to compressed MP4 videos and tracked using single-animal models in SLEAP^72^ (v1.3.3). 39 keypoints on the arms, hands, face, and water spout were tracked using separate single-animal models trained for each camera view. 2D pose data was filtered (median filter span = 5 frames; score threshold = 0.05; offset_threshold = 20 px) before 3D triangulation was performed using Aniposelib^73^ (v0.7.2). Cameras were calibrated using synchronized videos of a Charuco board target, and calibrations were optimized using bundle adjustment in Anipose^73^ (v0.9.0). 3D triangulation was performed with optimization on temporal constraints (n_deriv_smooth = 3; scale_smooth = 2; reproj_error_threshold = 3) in chunks of 1000 frames with a 15 frame overlap between chunks (adapted from Anipose v1.1.24). 3D pose data was imported in MATLAB and low-pass filtered at 40 Hz using the MATLAB *filtfilt* function with a low-pass FIR filter generated using the MATLAB *designfilt* function (StopbandFrequency = 60 Hz; PassbandRipple = 0.5; StopbandAttenuation = 65). Gaps of missing data no larger than 50 frames were interpolated using the ‘makima’ method. The spout position was set to its median value to correct for labeling jitter since it remained stationary for the duration of each recording session. The 3D pose, behavioral events, and electrophysiological data streams were aligned in MATLAB.

Trials were identified based on the timing of the Go cue onset. The continuous 3D pose data were segmented into trials starting from the onset of the enforced hold period and ending when the response window had elapsed. Hand kinematics were based on the position of the first knuckle of the 3rd digit on the right (ipsilateral) hand. Submovements were identified as hand speed minima that coincided within ± 5 ms of a local minimum in the radius of curvature^74^. Movement onset was defined as the start of the first submovement where the hand speed exceeded 50 mm/s and left the bounding box around the home position. The end of the reach was defined as the end of a submovement that resulted in a spout contact or a direction reversal in the anterior-posterior direction. Valid reach attempts for analysis were identified based on: (1) having a valid starting position where contact with the perch was detected and the right hand was located within a predefined bounding box around the perch defining a home position of 7 mm x 5 mm x 12 mm around the mean hand position at rest; and (2) having a reach attempt within the response window.

### *In vivo* electrophysiology

The optetrode drive components were custom designed and 3D printed in FormLabs Grey Pro resin (**Fig. 1A**). Each optetrode consisted of a 20 mm long ø 200 µm core 0.39 NA optical fiber (ThorLabs CFML12L20) and 8 tetrode bundles. Each tetrode bundle was spun from 12.5 μm Tungsten wire (California Fine Wire), threaded through polyimide tubing in the drive assembly, and epoxied to the fiber. The optetrode was epoxied to a guide cannula in a drive assembly that was coupled to the drive body by a M1 x 0.25 mm threaded drive screw and two sliding support cannulas. A 36-channel electrode-interface-board (EIB) (Neuralynx; EIB-36-PTB) was also epoxied to the drive body. The tetrode wires were cut to a length extending 500 μm below the tip of the optical fiber and gold-electroplated to an impedance of 50-100 kOhm using a Nano-Z board. The optetrode was rinsed in deionized water for 1 minute before implantation.

Extracellular voltage signals were acquired through a 32-channel Intan RHD headstage (Intan Technologies #C3314) connected to an OpenEphys v2 acquisition board. Signals were recorded at 30 kHz through the OpenEphys GUI (v0.5.5.3) with at least one of the 32 channels serving as a reference. Raw unfiltered voltage traces were saved for spike sorting. To visualize spikes in the voltage traces, we filtered the voltage traces with a 300-6000 Hz bandpass filter and subtracted a common average reference. The microdrive was moved down 25-50 µm at the end of each recording session using the drive screw to sample different units across sessions.

Spike sorting was performed using KiloSort4^75^ (v4.0.36) in SpikeInterface^76^ (v0.102.3) using custom-written Python scripts. Channels were grouped into tetrodes using a user-defined probe map. Before sorting, voltage traces were bandpass filtered from 300-6000 Hz, and a global common median reference was subtracted. KiloSort4 was run on its default settings. Redundant clusters were removed, and sorted spikes were manually curated using Phy (v2.0b6). Spike timestamps and quality metrics were subsequently imported into MATLAB and filtered to select for well-isolated single units using the following metrics: SNR > 3.5; sliding RP violations < 0.05; L-ratio < 0.05. Optogenetic identification of units was based on their responses to light pulse trains of varying frequencies (5/10/20/40 Hz, 5 ms square pulses) delivered at the beginning and end of each recording session. Units were considered light-responsive based on the following criteria: (1) light-evoked spikes occurring within 10 ms of light onset were observed with a minimum reliability of 50% of light pulses; (2) the coefficient of variation of the time to first light-evoked spike was less than 0.5; and (3) the *P* value calculated using the Stimulus-Associated Latency Test^77^ was less than 0.05 (test window = 10 ms; bin size = 1 ms; baseline window = 500 ms before start of a light pulse train). Tetrode bundles were determined to be in the LRN if at least 1 unit was identified as light responsive. Analysis was performed only on well-isolated units from tetrode bundles putatively in the LRN (*n* = 63 units, 3 mice).

Peri-event time histograms were calculated in 5 ms time bins aligned to the time of the event (reach onset) and smoothed with a 25 ms Gaussian filter for visualization. To identify reach modulated units, we performed a ZETA test^47^ on each unit’s activity in a window -300 ms to 300 ms aligned to reach onset, and units with P < 0.01 were considered significantly modulated. The response latency for each unit was estimated using latenZy^48^, a recursive version of the ZETA test. Trial-averaged activity for each unit (**Fig. 1G**) was normalized by the mean and standard deviation of the unit’s mean firing rate in the window of -300 ms to -100 ms before movement onset.

### Kinematic encoding models

The design of our kinematic encoding model was based on the MATLAB implementation of neuroGLM^78^ and run using custom-written MATLAB scripts. To account for potential temporal offsets between kinematic encoding in neural activity and the actual movement kinematics, we included a constant lag that describes the offset in the kinematics relative to the aligned spike times. Different lags in the range of -250 ms to 250 ms were tested for each unit in 25 ms steps. The lag was applied as an offset to window used for extracting kinematic features for each trial, and the same lag was applied to across kinematic features. Up to 17 kinematic features (**Fig. S2**) were extracted for each trial and concatenated across trials to create the kinematic regressors in the design matrix. Missing data were imputed using the mean value of the 10 nearest neighbors for any trials containing missing values, and data was interpolated to 1 ms bins to match the spiking data. Spikes were binned (bin size = 1 ms), and spike history regressors were constructed by lagging the binned spikes from 1 ms to 100 ms in 1 ms steps. Separate Poisson generalized linear models (log link function) were fit for each unit using ridge regression and nested cross-validation, with an inner 5-fold cross-validation for parameter selection using a grid search for the best lag and lambda (regularization penalty) on a validation set, and an outer 10-fold cross-validation for model evaluation on held-out test set. Model weights were initialized using ordinary least squares regression and optimized using the *fminunc* function with the negative log posterior as the loss function. Model coefficients were split into separate vectors for kinematic regressors and spike history regressors before generating spike predictions on lagged kinematic regressors from held-out test trials using the linear-non-linear-Poisson model with an exponential non-linearity and the fitted spike history filter (**Fig. 2A**).

The full model (all regressors), hand model (hand/end-effector kinematics with spike history), and joints model (shoulder/elbow kinematics with spike history) were evaluated based on: 1) the mean percentage of deviance explained by the model over the null model across the cross-validation outer folds; and 2) R^2^ values of the PETH from spikes predicted by the model compared to the actual PETH. Additionally, we calculated the difference in the mean percentage of deviance explained by each model and the mean deviance explained by a “null” model containing only spike history regressors (no kinematics) and tested the difference for statistical significance using a modified two-tailed T test for comparisons on cross-validated model performance metrics^79^ with correction for multiple comparisons using the Holm-Bonferroni method (6 comparisons, alpha = 0.05).

Seven additional “single variable” reduced models containing only one kinematic feature with its first derivative (Hand-AP, Hand-LR, Hand-DV, Shoulder-Flex, Shoulder-Abd, Shoulder-Rot, Elbow-Flex) and spike history regressors were fit to assess the unique contribution of each feature since many features were highly correlated. For **Fig. 2G**, we compared the difference in the mean deviance explained by these models over the model containing only spike history regressors and expressed that difference for each reduced model as a percentage of the difference in the mean deviance explained by the full model over the model containing only spike history regressors.

### Anesthetized extracellular recordings

Adult *VGluT1-Cre;Rosa26-LNL-GtACR1-FusionRed* mice were anesthetized with isoflurane and placed in a stereotaxic frame. The skin and overlying fascia were cut and retracted, and the skull was cleaned with cotton swabs and dried. A headplate was affixed to the skull with UV curing dental cement (Tetric EvoFlow). The animal was then removed from isoflurane, administered 1.2 mg/kg urethane, and transferred to an acute recording rig. The headplate was clamped at an angle to dorsiflex the head at ∼30° from horizontal to expose obex. A Cambridge Neurotech 32-channel P-2 silicon probe with an optical fiber positioned ∼500 microns from the tips was lowered into the brainstem at 1.2 mm lateral, 0 mm rostral, and 2.2 mm ventral from obex. Neural activity was captured using the Blackrock Microsystems Cerebus data acquisition system at 30 kHz, and bandpass filtered between 250-5000 Hz. 5 s long continuous power (0.4-5 mW) 473 nm light stimuli (Shanghai Laser BL473T8) were triggered by the analog output of the digital acquisition system. 10 trials were performed for each power level. Spiking events were defined as threshold crossing at least 2.5 standard deviations above the mean. Spikes were sorted using Plexon offline sorter, and the data were organized in NeuroExplorer. Electrodes were coated in DiI, and electrode tracks were confirmed histologically.

### Pellet reaching task

The training procedures and reaching box design were based on methods in prior studies^20,80^. Before training, animals were food deprived to 80% of their original body weight. Mice were given 3 g of pellets (20 mg, 3 mm diameter; Bio-Serv F05301) at the end of each day to maintain food restricted weight and habituate to the pellets used for the task. Following 2–3 days of food deprivation and habituation, freely-moving mice were placed individually into a clear acrylic box 200 mm tall, 80 mm wide and 195 mm long, with a 10 mm wide and 90 mm high opening on the front of the box. All walls were 3 mm thick, except for the front wall, which was 2 mm thick. A 3D-printed pellet holder 20 mm tall and 30 mm in diameter was placed 12 mm from the opening of the box in a plastic pedestal that was affixed to the front of the box on the side of the opening ipsilateral to the reaching hand. Pellets were manually loaded onto the pellet holder before the beginning of each trial. Mice remained in the box for 20 minutes per day. Mice were trained for 20 min or 30 successful reaches each day, whichever occurred first. Proficiency was achieved once the mice could retrieve at least 30 pellets in less than 15 mins.

### Kinematic tracking for chronic LRN ablation

Two high-speed monochrome cameras (Sentech STC-MBS241U3V or Basler acA720-520um) were used to acquire high-speed videos of reach trials. Separate setups were used to record from right-handed and left-handed mice. Cameras were synchronously triggered at 200 frames per second using a shared trigger signal from a pulse generator that was sent to the cameras through the camera GPIO. IR or red lights were placed around the box for illumination. Separate video files were acquired for each trial, and the frames marking the start and end of the reach were manually annotated. The position of the knuckle on the third digit was labeled using DeepLabCut^81,82^ (v2.1.8). Labeled videos were then tracked using MAXTRAQ 2D software (Innovision Systems), and manual corrections were performed on frames where tracking failed or was incorrect due to occlusions or labeling errors. The position of the pellet and three fixed reference points on the box were also manually labeled. After manual curation of the 2D pose data, 3D coordinates were triangulated using MAXTRAQ 3D. Camera calibrations were performed in MAXTRAQ 3D using a 3D-printed reference structure. 3D pose data from MAXTRAQ was then imported into MATLAB for kinematic analyses.

### Kinematic tracking for acute LRN photoinhibition

Two or four high-speed monochrome cameras (Basler acA720-520um) were used to acquire high-speed videos of reach trials. Separate setups were used to record from right-handed and left-handed mice. Cameras were synchronously triggered at 200 frames per second using a shared trigger signal from a pulse generator that was sent to the cameras through the camera GPIO. IR or red lights were placed around the box for illumination. On photoinhibition (Light-On) trials, a 473 nm laser (OptoEngine MBL-F-473-300mW) was manually controlled using a 5V TTL signal to deliver light at constant power (1–2.5 mW). Stimulus onset was manually triggered during the mouse’s approach to the box slot and lasted until the end of the retrieval (success) or when the pellet fell from the pedestal (miss). A red LED connected to the same control signal was placed outside of the box in the field of view of at least one camera for capturing the timing of the light stimulus for each trial in video. Light-On trials were pseudorandomized at 20% every 10 trials using the *randperm* function in MATLAB. Separate video files were acquired for each trial, and the frames marking the start and end of the reach and light stimulation onset were manually annotated. Raw video data was converted to compressed MP4 videos and tracked using single-animal models in SLEAP^72^ (v1.3.3). 14 keypoints on the arm, hand, head, and fixed reference points on the box were tracked using separate single-animal models trained for each camera view. 2D pose data was filtered (median filter span = 5 frames; score threshold = 0.05; offset_threshold = 20 px) before 3D triangulation was performed using Aniposelib^73^ (v0.7.2). Cameras were calibrated using synchronized videos of either a Charuco board target or a 3D-printed reference structure, and calibrations were optimized using bundle adjustment in Anipose^73^ (v0.9.0). 3D triangulation was performed with optimization on temporal constraints (n_deriv_smooth = 3; scale_smooth = 2; reproj_error_threshold = 3) in chunks of 1000 frames with a 15 frame overlap between chunks. 3D pose data were imported into MATLAB and filtered using a score threshold of 0.4 with missing data interpolated using the ‘makima’ method before kinematic analyses.

### Pellet reaching kinematic analyses

3D pose data were imported in MATLAB and low-pass filtered at 40 Hz using the MATLAB *filtfilt* function with a low-pass IIR filter generated using the MATLAB *designfilt* function (FilterOrder = 6; StopbandFrequency = 60 Hz; StopbandAttenuation = 65). To account for potential translations and rotations due to changes in the position of the box across trials or sessions, we performed rigid transformations on the coordinates to align the three fixed reference points across trials, using the most anterior point on the exterior of the box as the origin. Trials where the reference point positions were considered outliers using the MATLAB *isoutlier* function with the ‘median’ method were excluded from kinematic analysis. Body orientation for calculating shoulder angles was estimated based on the azimuth of a line segment connecting the back of the head to the nose. Hand kinematics were based on the position of the first knuckle of the 3rd digit on the hand used for grasping the pellet. To compute features that depended on finding the mean trajectory, trajectories were interpolated to a standardized reach duration (1000 samples per trajectory) using the MATLAB *interp1* function on the X, Y, and Z time series separately. Mean trajectories were computed from interpolated trajectories. To quantify trajectory variability, we computed the trajectory RMSE as the square root of the mean squared pointwise distance of each interpolated trajectory from the mean trajectory. Submovements were identified as hand speed minima that coincided within ± 5 ms of a local minimum in the radius of curvature.

### Statistical analyses

Two-way repeated measures ANOVA was performed in GraphPad Prism (v11.0.2). All other statistical analyses were performed in MATLAB (r2025b). Bootstrapping was performed by resampling mice in each group using the MATLAB *bootci* function with 10,000 iterations.

## SUPPLEMENTAL INFORMATION

Supplemental Figures S1–S8

Supplemental Video S1

---

**Figure S1.**
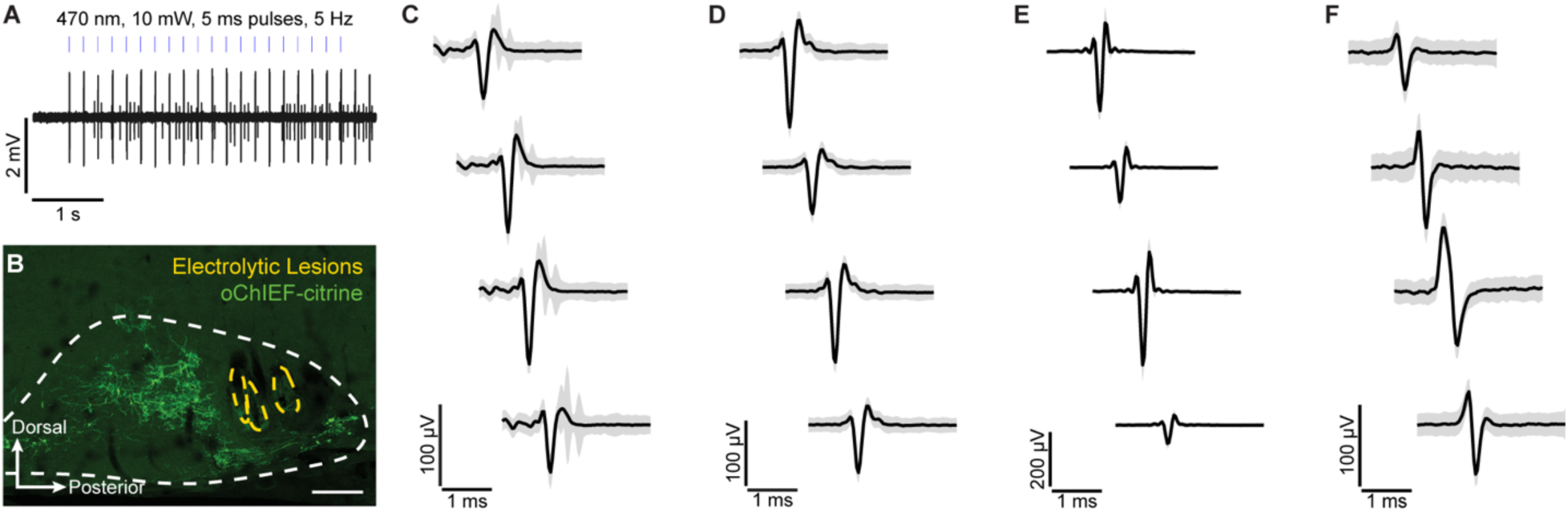
Identification of putative LRN recording sites. Related to Figure 1. (A) Example of a band-pass filtered voltage trace from one recording channel (black) aligned to a train of light pulses (blue) showing time-locked light-evoked unit responses. (B) Tiled confocal image from a sagittal section showing expression of oChIEF (green) and the location of electrolytic lesions (yellow) made to mark the last position of the tetrode bundles. White dashed line: LRN boundary. Scale bar: 300 µm. (C-F) Mean waveforms across a tetrode bundle for the four example units in Figure 1E. Shaded area: standard deviation.

**Figure S2.**
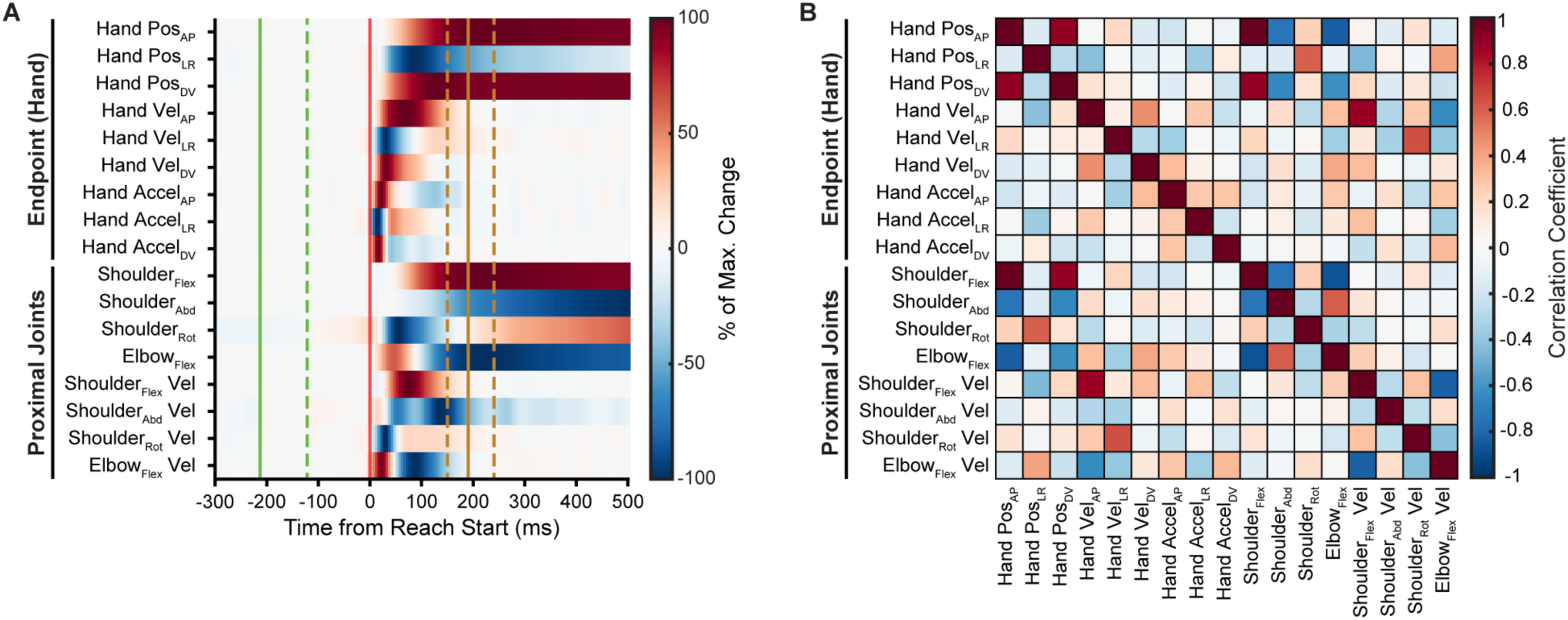
End-effector (hand) and proximal joint kinematics during head-fixed water reaching are correlated. Related to Figure 2. (A) Trial-averages for kinematic features aligned to movement onset. Each variable is baseline subtracted and normalized to the maximum change from baseline. The baseline was calculated as the mean in the window from -300 ms to -100 ms before movement onset during the enforced hold period. Pos: position. Vel: velocity. Accel: acceleration. (B) Matrix of correlation coefficients across pairs of kinematic regressors showing strong correlations between some end effector (hand) and proximal joint kinematics.

**Figure S3.**
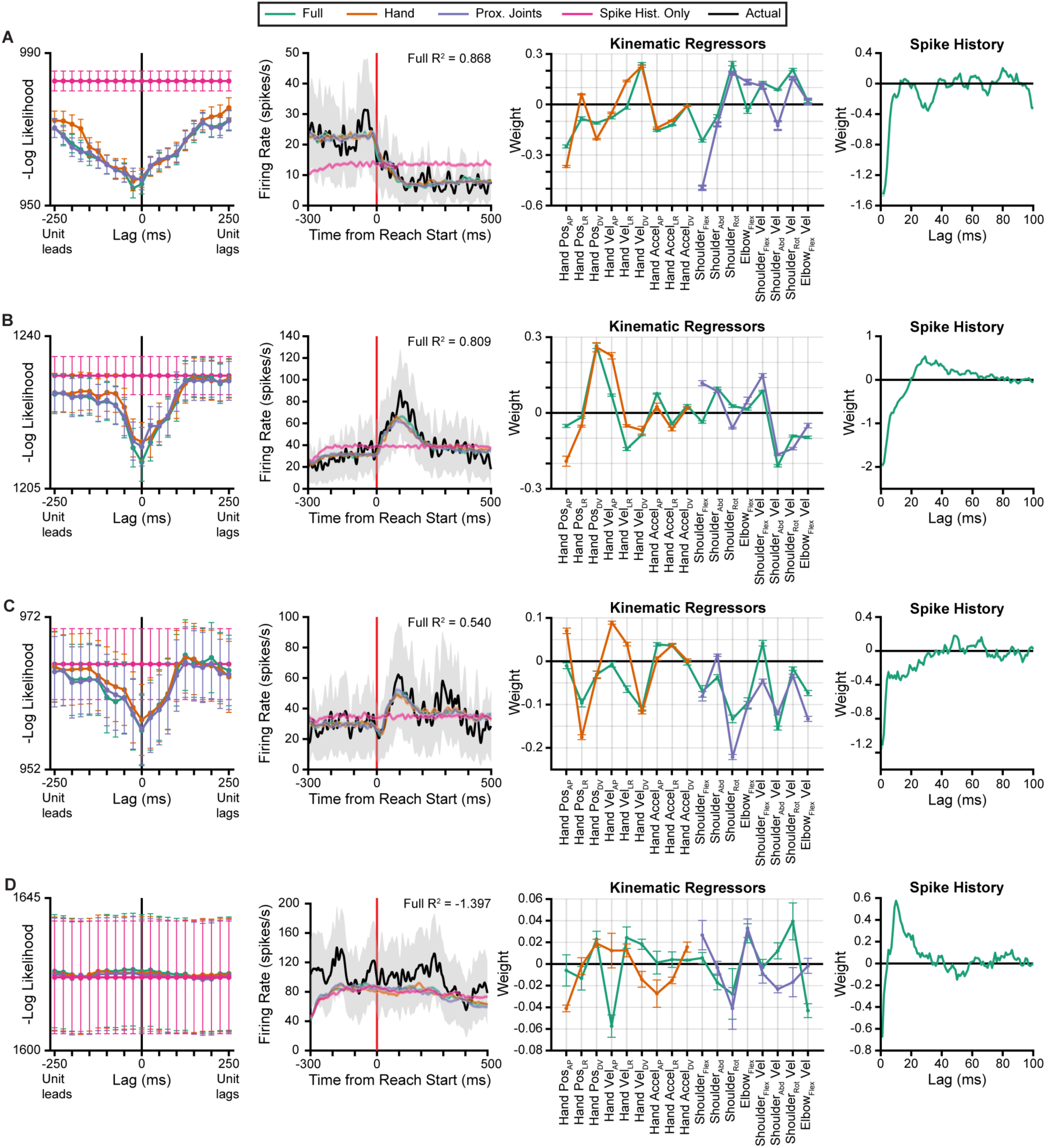
Examples of encoding model fits. Related to Figure 2. Four additional examples of encoding model fits and regressor weights. Units are ordered from (A) to (D) in decreasing order of the full model PETH R^2^. Units in (A) – (C) are movement modulated, and the unit in (D) was unmodulated. Regressor weights shown are the cross-validated mean. Error bars: SEM.

**Figure S4.**
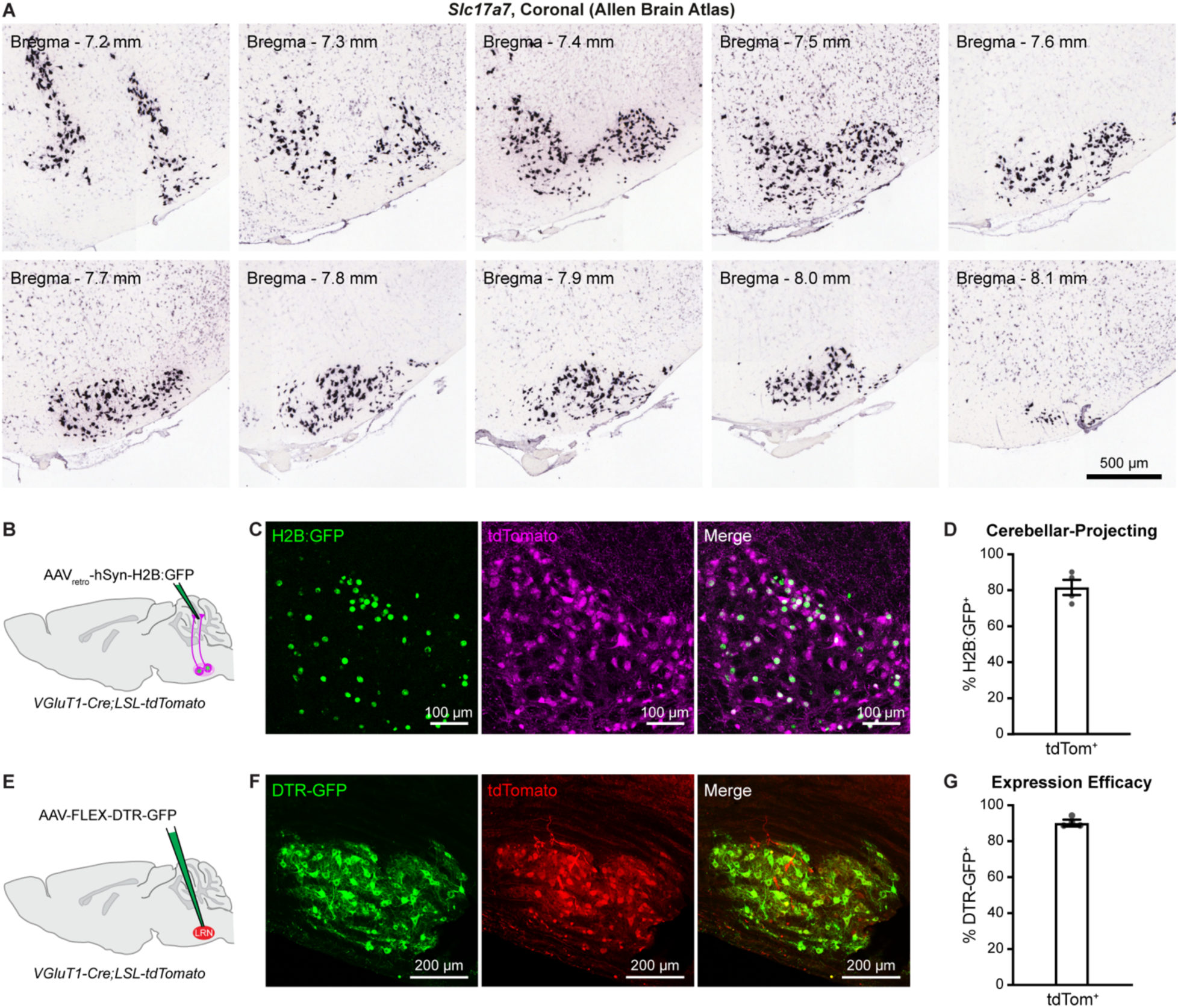
Validation of strategy for LRN ablation. Related to Figure 3. (A) Montage of coronal sections from the Allen Brain Atlas showing expression of *Slc17a7* (VGluT1) in the LRN but not surrounding structures. Scale bar: 500 µm. (B) Schematic of experiment quantifying VGluT1 expression in cerebellar-projecting LRN neurons that were labeled using AAV_retro_-hSyn-H2B:GFP injected into the cerebellar cortex (lobule V, simplex). VGluT1-expressing cells were labeled genetically using a conditional tdTomato reporter (*VGluT1-Cre;LSL-tdTomato*). (C) Confocal images taken from coronal brainstem sections showing H2B:GFP labeled nuclei (green) colocalized with VGluT1-expressing LRN neurons (pink). Scale bar: 100 µm. (D) Quantification of VGluT1 expression in cerebellar-projecting LRN neurons based on co-localization between H2B:GFP and tdTomato. Bar plot shows the mean and SEM, and black dots show the percentage of co-labeled cells from individual mice (mean = 81.67%; *n*= 4 mice). (E-G) Quantification of viral DTR expression efficacy. DTR expression was quantified based on the GFP marker (green), and VGluT1-expressing cells were labeled using a conditional tdTomato reporter (red). Bar plot shows the mean and SEM, and black dots show the percentage of co-labeled cells from individual mice (*n*= 4 mice; mean = 90.52%).

**Figure S5.**
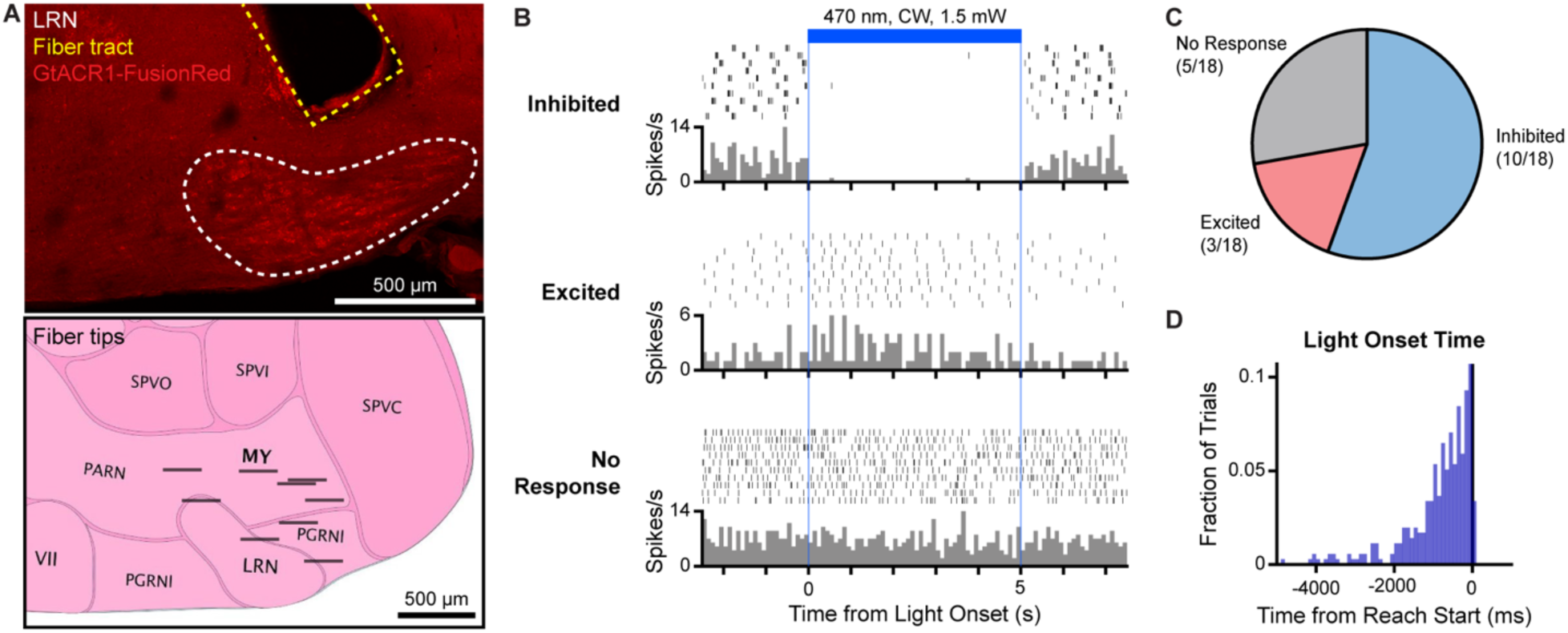
Validation of optogenetic LRN inactivation. Related to Figure 4. (A) *Top*: Tiled confocal image of a sagittal brainstem section showing the location of a fiber tract (yellow dashed outline) relative to the LRN (white dashed outline), marked by red fluorescence from the FusionRed tag on GtACR1. *Bottom*: Sagittal schematic from the Allen Reference Mouse Brain Atlas showing the approximate locations of fiber tips across the 9 mice in the dataset. (B) Extracellular recordings from LRN units of anesthetized *VGluT1-Cre;LSL-GtACR1* mice during photostimulation. Acute recordings were performed using a 32-channel silicon probe coupled to a fiber optic to deliver 470 nm light (1-2 mW constant power, 5 s continuous). The rasters and PETH across 10 photostimulation trials are shown for three example units with different response types. Inhibited units typically showed complete or near-complete silencing for the full duration of photostimulation. Excited units typically showed a brief and delayed increase in mean firing rate during photostimulation. CW: continuous wave. (C) Pie chart showing the proportion of units displaying each response type (*n* = 18 units, 2 mice). (D) Distribution of light onset times during pellet reaching aligned to the start of movement (*n* = 469 Light-On trials; mean = -859.7 ms; standard deviation = 1216.7 ms; median = -555 ms; IQR = 848.75 ms).

**Figure S6.**
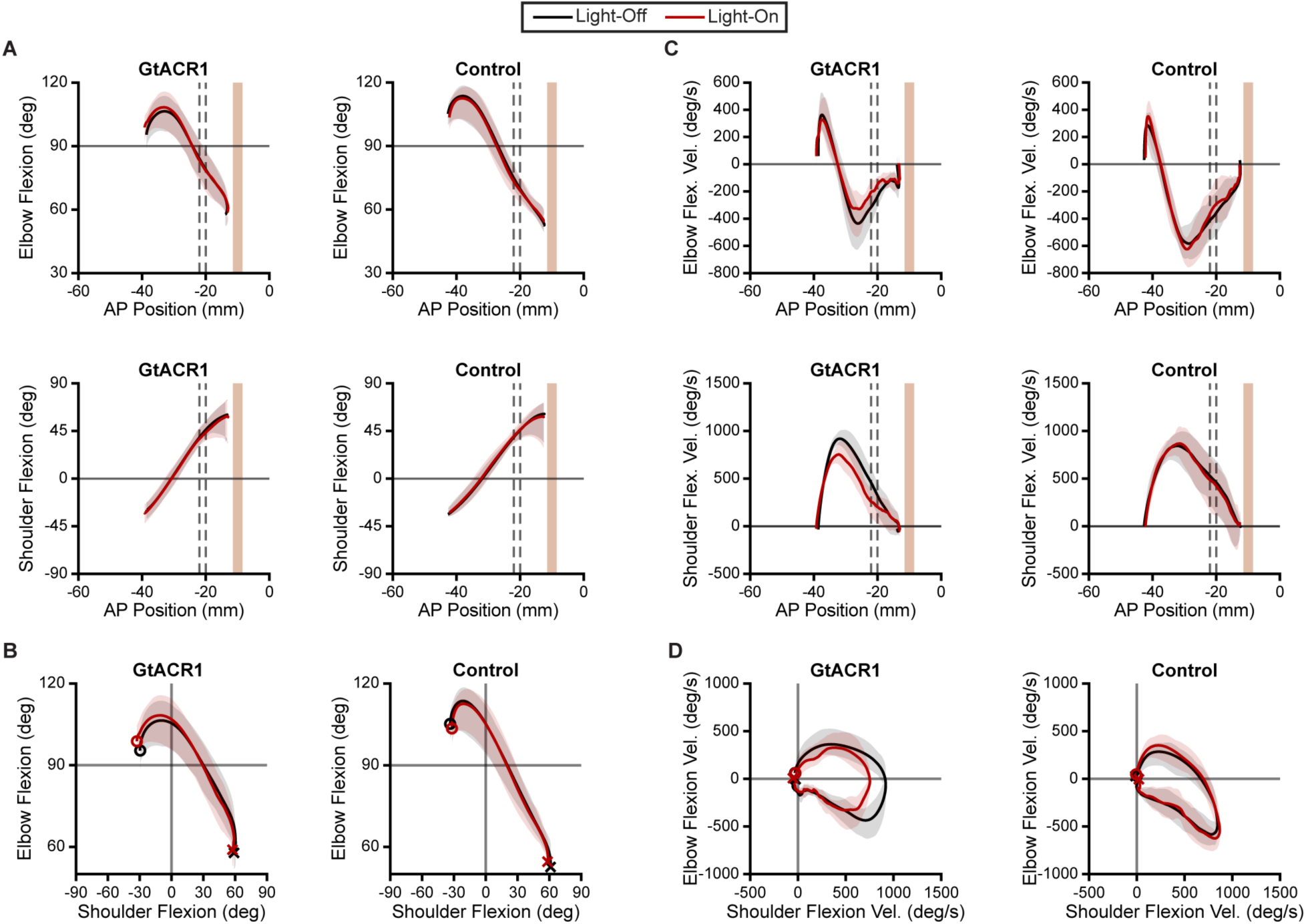
Coordination between shoulder and elbow joints was not affected by acute LRN inactivation. Related to Figure 4. (A) Mean elbow (top) and shoulder (bottom) flexion angles during reaching as a function of hand AP position. Gray dashed lines indicate the position of the box opening. Brown box indicates the AP position and width of the pellet. (B) Mean elbow flexion versus shoulder flexion angles during reaching. Circles mark the start of movement, and crosses mark the end of movement. Light-Off and Light-On reaches showed similar relationships between elbow and shoulder flexion, with both joints being moved in a coordinated rather than isolated or decomposed manner throughout the reach. (C) Mean elbow (top) and shoulder (bottom) flexion angular velocities during reaching as a function of hand AP position. Gray dash lines indicate the position of the box opening. Brown box indicates the AP position and width of the pellet. (D) Mean elbow flexion velocity versus shoulder flexion velocity during reaching. Circles mark the start of movement, and crosses mark the end of movement. Mean across mice by group (*n* = 4 Control, 5 GtACR1). Shaded area: bootstrapped 95% confidence intervals.

**Figure S7.**
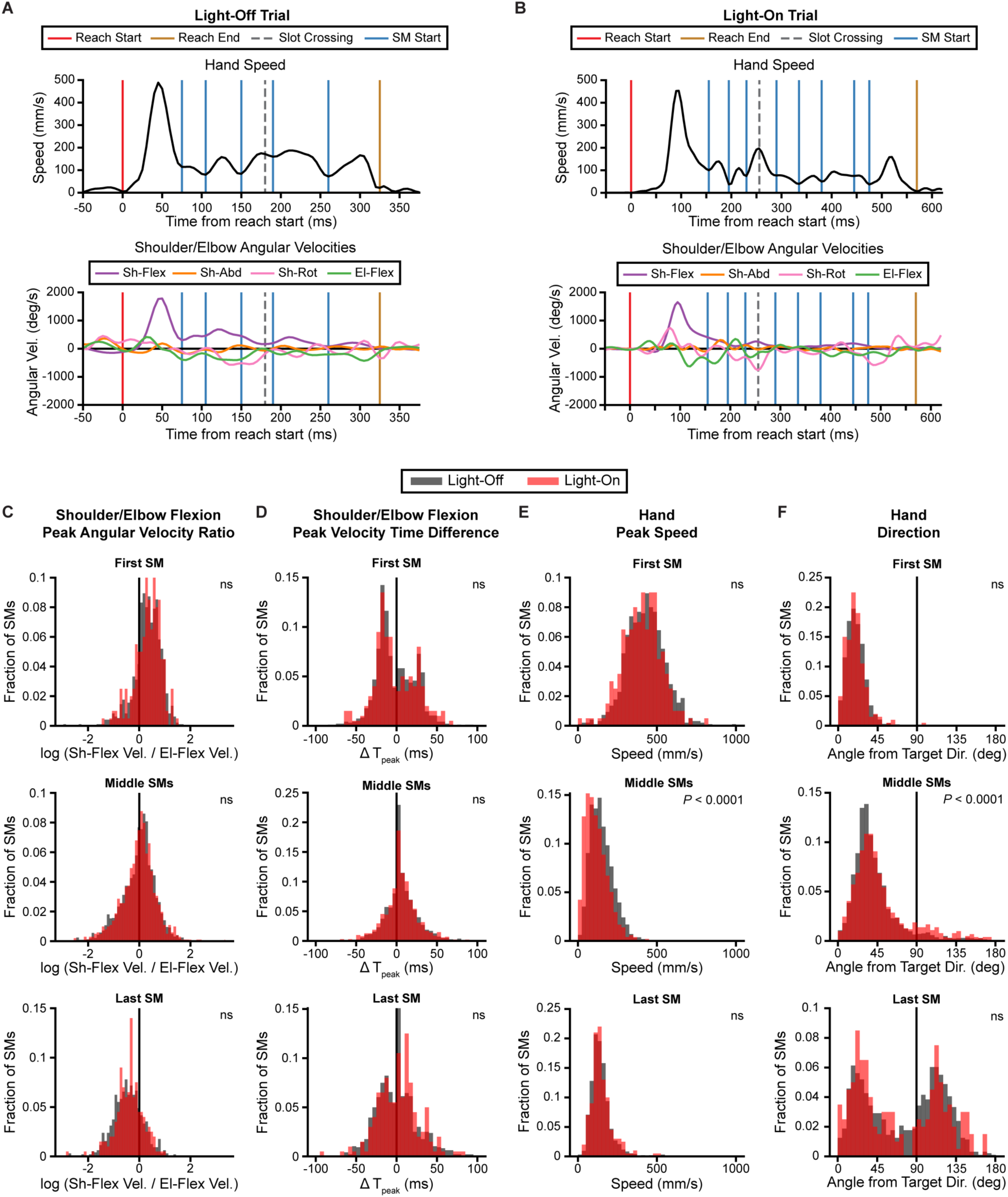
Hand speed and directional variability of intermediate submovements were affected by acute LRN inactivation. Related to Figure 4. (A-B) Hand (top) and proximal joint (bottom) kinematics for a representative Light-Off (left) and Light-On (right) trial. The first submovement of a reach is typically the lift-off where the hand leaves the ground and reaches the highest peak speed during the reach, with both elbow flexion and shoulder extension during this initial lift-off phase. Note the increase in the number of submovements in the Light-On trial. Red line: start of a reach defined by onset of hand movement. Blue lines: start of a submovement (SM starts). Dashed gray line: time of box opening crossing. Brown line: end of the reach attempt. (C-F) Metrics describing shoulder-elbow joint coordination and hand kinematics by submovement. Separate distributions are shown for the first submovement (top row), last submovement (bottom row), and intermediate submovements (middle row) for Light-Off (black) versus Light-On (red) trials. Shoulder-elbow coordination was not different between Light-On and Light-Off trials for any submovements. Hand movement direction is the angle between the 3D vector describing the displacement of the hand during the submovement and the angle from the hand position at the start of the submovement to the target (pellet) position. Acute LRN inactivation reduced the maximum speed (Light-Off mean ± SD = 151.2 ± 73.6 mm/s; Light-On mean ± SD = 118.3 ± 72.9 mm/s) and increased the deviation from the target direction (Light-Off mean ± SD = 41.9 ± 26.9 °; Light-On mean ± SD = 49.4 ± 33.8 °) for intermediate submovements but not the first or last submovements. Two-sample Kolmogorov-Smirnov test, ns: not significant.

**Figure S8.**
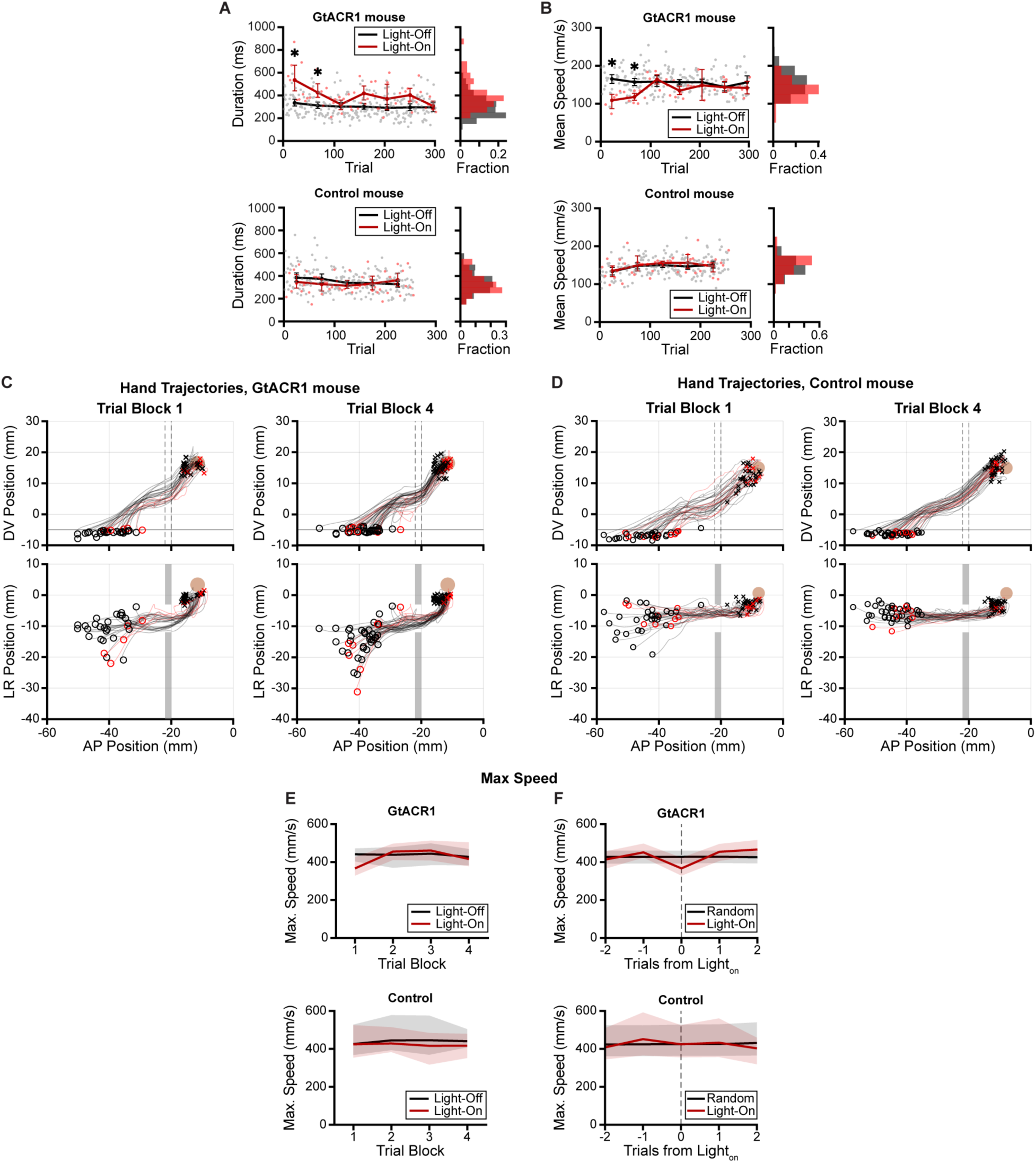
Reach kinematics adapted to acute LRN inactivation. Related to Figure 4. (A-B) Reach duration (A) and mean speed (B) across trials from a representative GtACR1 mouse (top) and Control mouse (bottom). Data for individual trials are shown (gray: Light-Off; red: Light-On) and ordered chronologically. Trials are grouped into non-overlapping blocks of 50 trials and separated into Light-Off and Light-On trials to calculate the mean by trial blocks and trial type (thick lines with error bars). Error bars: bootstrapped 95% confidence intervals. * Bootstrap *P* < 0.05. (C-D) Plots of hand trajectories on individual trials from the 1^st^ and 4^th^ trial blocks for the same representative mice viewed from the side (*top*) or top-down (*bottom*). Trajectories are color-coded by trial type (gray: Light-Off; red: Light-On). Circles denote the hand position at the start of the reach, and crosses denote the hand position at the end of the reach. Gray dashed lines: AP position of box opening in the side view. Gray bars: position of the walls of the acrylic box in the top-down view. Brown circle: pellet position. (E) Mean of the maximum hand speed on Light-On (red) versus Light-Off (black) trials over consecutive trial blocks. Shaded area: bootstrapped 95% confidence interval. Bootstrap *P* > 0.05. (F) Mean of the maximum hand speed on trials adjacent to Light-On trials (red) or an equal number of randomly drawn trials (black). Shaded area: bootstrapped 95% confidence interval. Bootstrap *P* > 0.05.

**VIDEO S1**

Video of an example Light-Off trial and the next Light-On trial from a representative *VGluT1-Cre;LSL-GtACR1* mouse. An LED light in the right side of the video indicates when the 470 nm laser stimulation is on. Videos were acquired at 200 frames per second and played back at 25 frames per second (1/8 speed).

## REFERENCES

1. Wolpert, D.M., and Ghahramani, Z. (2000). Computational principles of movement neuroscience. Nat Neurosci 3, 1212–1217. 10.1038/81497.

2. Shadmehr, R., Smith, M.A., and Krakauer, J.W. (2010). Error correction, sensory prediction, and adaptation in motor control. Annu Rev Neurosci 33, 89–108. 10.1146/annurev-neuro-060909-153135.

3. Miall, R.C., and Wolpert, D.M. (1996). Forward Models for Physiological Motor Control. Neural Netw. 9, 1265–1279. 10.1016/s0893-6080(96)00035-4.

4. Wolpert, D.M., Miall, R.C., and Kawato, M. (1998). Internal models in the cerebellum. Trends Cogn Sci 2, 338–347. 10.1016/s1364-6613(98)01221-2.

5. Todorov, E., and Jordan, M.I. (2002). Optimal feedback control as a theory of motor coordination. Nat Neurosci 5, 1226–1235. 10.1038/nn963.

6. Scott, S.H. (2004). Optimal feedback control and the neural basis of volitional motor control. Nat Rev Neurosci 5, 532–545. 10.1038/nrn1427.

7. Shadmehr, R., and Krakauer, J.W. (2008). A computational neuroanatomy for motor control. Exp. Brain Res. 185, 359–381. 10.1007/s00221-008-1280-5.

8. Wagner, M.J., and Smith, M.A. (2008). Shared Internal Models for Feedforward and Feedback Control. J. Neurosci. 28, 10663–10673. 10.1523/jneurosci.5479-07.2008.

9. Azim, E., and Alstermark, B. (2015). Skilled forelimb movements and internal copy motor circuits. Curr. Opin. Neurobiol. 33, 16–24. 10.1016/j.conb.2014.12.009.

10. Thanawalla, A.R., Chen, A.I., and Azim, E. (2020). The Cerebellar Nuclei and Dexterous Limb Movements. Neuroscience 450, 168–183. 10.1016/j.neuroscience.2020.06.046.

11. Illert, M., and Lundberg, A. (1978). Collateral connections to the lateral reticular nucleus from cervical propriospinal neurones projecting to forelimb motoneurones in the cat. Neurosci. Lett. 7, 167–172. 10.1016/0304-3940(78)90162-3.

12. Arshavsky, Yu.I., Gelfand, I.M., Orlovsky, G.N., and Pavlova, G.A. (1978). Messages conveyed by spinocerebellar pathways during scratching in the cat. II. Activity of neurons of the ventral spinocerebellar tract. Brain Res 151, 493–506. 10.1016/0006-8993(78)91082-x.

13. Alstermark, B., Lindström, S., Lundberg, A., and Sybirska, E. (1981). Integration in descending motor pathways controlling the forelimb in the cat. Exp. Brain Res. 42, 282–298. 10.1007/bf00237495.

14. Arshavsky, Y.I., Orlovsky, G.N., Pavlova, G.A., and Popova, L.B. (1986). Activity of C3-C4 propriospinal neurons during fictitious forelimb locomotion in the cat. Brain Res 363, 354–357. 10.1016/0006-8993(86)91022-x.

15. Alstermark, B., Lundberg, A., and Sasaki, S. (1984). Integration in descending motor pathways controlling the forelimb in the cat. Exp. Brain Res. 56, 279–292. 10.1007/bf00236284.

16. Pierrot-Deseilligny, E. (1996). Transmission of the cortical command for human voluntary movement through cervical propriospinal premotoneurons. Prog. Neurobiol. 48, 489–517. 10.1016/0301-0082(96)00002-0.

17. Isa, T., Ohki, Y., Seki, K., and Alstermark, B. (2006). Properties of Propriospinal Neurons in the C3–C4 Segments Mediating Disynaptic Pyramidal Excitation to Forelimb Motoneurons in the Macaque Monkey. J. Neurophysiol. 95, 3674–3685. 10.1152/jn.00103.2005.

18. Kinoshita, M., Matsui, R., Kato, S., Hasegawa, T., Kasahara, H., Isa, K., Watakabe, A., Yamamori, T., Nishimura, Y., Alstermark, B., et al. (2012). Genetic dissection of the circuit for hand dexterity in primates. Nature 487, 235–238. 10.1038/nature11206.

19. Alstermark, B., and Isa, T. (2012). Circuits for Skilled Reaching and Grasping. Annu Rev Neurosci 35, 559–578. 10.1146/annurev-neuro-062111-150527.

20. Azim, E., Jiang, J., Alstermark, B., and Jessell, T.M. (2014). Skilled reaching relies on a V2a propriospinal internal copy circuit. Nature 508, 357–363. 10.1038/nature13021.

21. Brodal, A. (1943). The cerebellar connections of the nucleus reticularis lateralis (nucleus funiculi lateralis) in rabbit and cat. Experimental investigations. Acta Psychiat Scand 18, 171–233. 10.1111/j.1600-0447.1943.tb09131.x.

22. Walberg, F. (1952). The lateral reticular nucleus of the medulla oblongata in mammals. A comparative–anatomical study. J Comp Neurol 96, 283–343. 10.1002/cne.900960205.

23. Künzle, H. (1973). The topographic organization of spinal afferents to the lateral reticular nucleus of the cat. J Comp Neurol 149, 103–115. 10.1002/cne.901490107.

24. Clendenin, M., Ekerot, C.-F., Oscarsson, O., and Rosén, I. (1974). Functional organization of two spinocerebellar paths relayed through the lateral reticular nucleus in the cat. Brain Res 69, 140–143. 10.1016/0006-8993(74)90379-5.

25. Künzle, H. (1975). Autoradiographic tracing of the cerebellar projections from the lateral reticular nucleus in the cat. Exp Brain Res 22, 255–266. 10.1007/bf00234768.

26. Corvaja, N., Grofová, I., Pompeiano, O., and Walberg, F. (1977). The lateral reticular nucleus in the cat—I. An experimental anatomical study of its spinal and supraspinal afferent connections. Neuroscience 2, 537–553. 10.1016/0306-4522(77)90050-1.

27. Kapogianis, E.M., Flumerfelt, B.A., and Hrycyshyn, A.W. (1982). Cytoarchitecture and cytology of the lateral reticular nucleus in the rat. Anat Embryol 164, 229–242. 10.1007/bf00318507.

28. Menétrey, D., Roudier, F., and Besson, J.M. (1983). Spinal neurons reaching the lateral reticular nucleus as studied in the rat by retrograde transport of horseradish peroxidase. J Comp Neurol 220, 439–452. 10.1002/cne.902200406.

29. Alstermark, B., and Ekerot, C. (2013). The lateral reticular nucleus: a precerebellar centre providing the cerebellum with overview and integration of motor functions at systems level. A new hypothesis. J Physiology 591, 5453–5458. 10.1113/jphysiol.2013.256669.

30. Zhang, Y., Narayan, S., Geiman, E., Lanuza, G.M., Velasquez, T., Shanks, B., Akay, T., Dyck, J., Pearson, K., Gosgnach, S., et al. (2008). V3 Spinal Neurons Establish a Robust and Balanced Locomotor Rhythm during Walking. Neuron 60, 84–96. 10.1016/j.neuron.2008.09.027.

31. Bui, T.V., Akay, T., Loubani, O., Hnasko, T.S., Jessell, T.M., and Brownstone, R.M. (2013). Circuits for Grasping: Spinal dI3 Interneurons Mediate Cutaneous Control of Motor Behavior. Neuron 78, 191–204. 10.1016/j.neuron.2013.02.007.

32. Pivetta, C., Esposito, M.S., Sigrist, M., and Arber, S. (2014). Motor-Circuit Communication Matrix from Spinal Cord to Brainstem Neurons Revealed by Developmental Origin. Cell 156, 537–548. 10.1016/j.cell.2013.12.014.

33. Zhang, J., Lanuza, G.M., Britz, O., Wang, Z., Siembab, V.C., Zhang, Y., Velasquez, T., Alvarez, F.J., Frank, E., and Goulding, M. (2014). V1 and V2b Interneurons Secure the Alternating Flexor-Extensor Motor Activity Mice Require for Limbed Locomotion. Neuron 82, 138–150. 10.1016/j.neuron.2014.02.013.

34. Alstermark, B., and Ekerot, C.-F. (2015). The lateral reticular nucleus; integration of descending and ascending systems regulating voluntary forelimb movements. Front Comput Neurosc 9, 102. 10.3389/fncom.2015.00102.

35. Yao, M., Nagamori, A., Maçãs, S.C., Azim, E., Sharpee, T., Goulding, M., Golomb, D., and Gatto, G. (2025). The spinal premotor network driving scratching flexor and extensor alternation. Cell Rep. 44, 115845. 10.1016/j.celrep.2025.115845.

36. Arshavsky, Yu.I., Gelfand, I.M., Orlovsky, G.N., and Pavlova, G.A. (1978). Messages conveyed by spinocerebellar pathways during scratching in the cat. I. Activity of neurons of the lateral reticular nucleus. Brain Res 151, 479–491. 10.1016/0006-8993(78)91081-8.

37. Kubin, L., Magherini, P.C., Manzoni, D., and Pompeiano, O. (1980). Responses of lateral reticular neurons to sinusoidal stimulation of labyrinth receptors in decerebrate cat. J. Neurophysiol. 44, 922–936. 10.1152/jn.1980.44.5.922.

38. Ezure, K., and Tanaka, I. (1997). Convergence of central respiratory and locomotor rhythms onto single neurons of the lateral reticular nucleus. Exp Brain Res 113, 230–242. 10.1007/bf02450321.

39. Xu, W., Jones, S., and Edgley, S.A. (2013). Event time representation in cerebellar mossy fibres arising from the lateral reticular nucleus. J Physiology 591, 1045–1062. 10.1113/jphysiol.2012.244723.

40. Mukherjee, D., Sokoloff, G., and Blumberg, M.S. (2018). Corollary discharge in precerebellar nuclei of sleeping infant rats. Elife 7, e38213. 10.7554/elife.38213.

41. Corvaja, N., Grofová, I., Pompeiano, O., and Walberg, F. (1977). The lateral reticular nucleus in the cat—II. Effects of lateral reticular lesions on posture and reflex movements. Neuroscience 2, 929–943. 10.1016/0306-4522(77)90116-6.

42. Santarcangelo, E., Pompeiano, O., and Stampacchia, G. (1981). Effects of kainic acid lesions of lateral reticular nucleus on posture and reflex movements. Arch. Ital. Biol. 119, 324–340.

43. Li, Z.-H., Zhang, C.-K., Qiao, Y., Ge, S.-N., Zhang, T., and Li, J.-L. (2020). Coexpression of VGLUT1 and VGLUT2 in precerebellar neurons in the lateral reticular nucleus of the rat. Brain Res. Bull. 162, 94–106. 10.1016/j.brainresbull.2020.06.008.

44. Koma, G.T., Ross, J.D., Campion, T.J., Rajavong, J., Zhang, Y., Smith, G.M., and Spence, A.J. (2026). Kinematics-Based Assessment of Reaching and Grasping Movements in LRN Ablated Animals Identifies a Role for the LRN in Endpoint Stabilization and Reach Timing. eNeuro 13, ENEURO.0147-26.2026. 10.1523/eneuro.0147-26.2026.

45. Guo, J.-Z., Sauerbrei, B.A., Cohen, J.D., Mischiati, M., Graves, A.R., Pisanello, F., Branson, K.M., and Hantman, A.W. (2021). Disrupting cortico-cerebellar communication impairs dexterity. eLife 10, e65906. 10.7554/elife.65906.

46. Calame, D.J., Becker, M.I., and Person, A.L. (2023). Cerebellar associative learning underlies skilled reach adaptation. Nat. Neurosci. 26, 1068–1079. 10.1038/s41593-023-01347-y.

47. Montijn, J.S., Seignette, K., Howlett, M.H., Cazemier, J.L., Kamermans, M., Levelt, C.N., and Heimel, J.A. (2021). A parameter-free statistical test for neuronal responsiveness. eLife 10, e71969. 10.7554/elife.71969.

48. Haak, R., and Heimel, J.A. (2025). LatenZy: nonparametric, binning-free estimation of latencies from neural spiking data. J. Neurophysiol. 134, 1953–1968. 10.1152/jn.00332.2025.

49. Kan, P.L. van, Gibson, A.R., and Houk, J.C. (1993). Movement-related inputs to intermediate cerebellum of the monkey. J. Neurophysiol. 69, 74–94. 10.1152/jn.1993.69.1.74.

50. Giaquinta, G., Casabona, A., Valle, M.S., Bosco, G., and Perciavalle, V. (1999). On the relation of rat’s external cuneate activity to global parameters of forelimb posture. NeuroReport 10, 3075–3080. 10.1097/00001756-199909290-00037.

51. Garifoli, A., Caserta, C., Bosco, G., Lombardo, S.A., Casabona, A., and Perciavalle, V. (2002). Kinematic features of passive forelimb movements and rat cuneate neuron discharges. Neuroreport 13, 267–271. 10.1097/00001756-200203040-00004.

52. Casabona, A., Valle, M.S., Bosco, G., and Perciavalle, V. (2008). Comparison of neuronal activities of external cuneate nucleus, spinocerebellar cortex and interpositus nucleus during passive movements of the rat’s forelimb. Neuroscience 157, 271–279. 10.1016/j.neuroscience.2008.09.006.

53. Mahn, M., Gibor, L., Patil, P., Malina, K.C.-K., Oring, S., Printz, Y., Levy, R., Lampl, I., and Yizhar, O. (2018). High-efficiency optogenetic silencing with soma-targeted anion-conducting channelrhodopsins. Nat Commun 9, 4125. 10.1038/s41467-018-06511-8.

54. Li, N., Chen, S., Guo, Z.V., Chen, H., Huo, Y., Inagaki, H.K., Chen, G., Davis, C., Hansel, D., Guo, C., et al. (2019). Spatiotemporal constraints on optogenetic inactivation in cortical circuits. Elife 8, e48622. 10.7554/elife.48622.

55. Bastian, A.J., Martin, T.A., Keating, J.G., and Thach, W.T. (1996). Cerebellar ataxia: abnormal control of interaction torques across multiple joints. J Neurophysiol 76, 492–509. 10.1152/jn.1996.76.1.492.

56. Oh, K., Cao, D., Cowan, N.J., and Bastian, A.J. (2025). Cerebellar reaching ataxia is exacerbated by timing demands and assistive interaction torques. Sci. Rep. 15, 22129. 10.1038/s41598-025-03731-z.

57. Osborne, L.C., Lisberger, S.G., and Bialek, W. (2005). A sensory source for motor variation. Nature 437, 412–416. 10.1038/nature03961.

58. Yang, J., Lee, J., and Lisberger, S.G. (2012). The Interaction of Bayesian Priors and Sensory Data and Its Neural Circuit Implementation in Visually Guided Movement. J. Neurosci. 32, 17632–17645. 10.1523/jneurosci.1163-12.2012.

59. Behling, S., and Lisberger, S.G. (2020). Different mechanisms for modulation of the initiation and steady-state of smooth pursuit eye movements. J. Neurophysiol. 123, 1265–1276. 10.1152/jn.00710.2019.

60. Amann, L.K., Casasnovas, V., and Gail, A. (2025). Visual target and task-critical feedback uncertainty impair different stages of reach planning in motor cortex. Nat. Commun. 16, 3372. 10.1038/s41467-025-58738-x.

61. Bosco, G., Poppele, R.E., and Eian, J. (2000). Reference Frames for Spinal Proprioception: Limb Endpoint Based or Joint-Level Based? J. Neurophysiol. 83, 2931–2945. 10.1152/jn.2000.83.5.2931.

62. Wagner, M.J., Kim, T.H., Kadmon, J., Nguyen, N.D., Ganguli, S., Schnitzer, M.J., and Luo, L. (2019). Shared Cortex-Cerebellum Dynamics in the Execution and Learning of a Motor Task. Cell 177, 669–682.e24. 10.1016/j.cell.2019.02.019.

63. Roš, H., Xie, Y., Sadeh, S., Takarabe, L.M., and Silver, R.A. (2026). High-dimensional bidirectional population coding in pontine mossy fiber inputs to the cerebellar cortex. Cell Rep. 45, 117933. 10.1016/j.celrep.2026.117933.

64. Oscarsson, O. (1965). Functional Organization of the Spino- and Cuneocerebellar Tracts. Physiol. Rev. 45, 495–522. 10.1152/physrev.1965.45.3.495.

65. Jiang, J., Azim, E., Ekerot, C.-F., and Alstermark, B. (2015). Direct and indirect spino-cerebellar pathways: shared ideas but different functions in motor control. Front Comput Neurosc 9, 75. 10.3389/fncom.2015.00075.

66. Muscinelli, S.P., Wagner, M.J., and Litwin-Kumar, A. (2023). Optimal routing to cerebellum- like structures. Nat. Neurosci. 26, 1630–1641. 10.1038/s41593-023-01403-7.

67. Wolpert, D.M., Ghahramani, Z., and Jordan, M.I. (1995). Are arm trajectories planned in kinematic or dynamic coordinates? An adaptation study. Exp. Brain Res. 103, 460–470. 10.1007/bf00241505.

68. Bollu, T., and Goulding, M. (2025). A neural geometry for forelimb proprioception in the cervical spinal cord. bioRxiv, 2025.09.26.678887. 10.1101/2025.09.26.678887.

69. Huang, C.-C., Sugino, K., Shima, Y., Guo, C., Bai, S., Mensh, B.D., Nelson, S.B., and Hantman, A.W. (2013). Convergence of pontine and proprioceptive streams onto multimodal cerebellar granule cells. Elife 2, e00400. 10.7554/elife.00400.

70. Madisen, L., Zwingman, T.A., Sunkin, S.M., Oh, S.W., Zariwala, H.A., Gu, H., Ng, L.L., Palmiter, R.D., Hawrylycz, M.J., Jones, A.R., et al. (2010). A robust and high-throughput Cre reporting and characterization system for the whole mouse brain. Nat. Neurosci. 13, 133–140. 10.1038/nn.2467.

71. Galiñanes, G.L., Bonardi, C., and Huber, D. (2018). Directional Reaching for Water as a Cortex-Dependent Behavioral Framework for Mice. Cell Reports 22, 2767–2783. 10.1016/j.celrep.2018.02.042.

72. Pereira, T.D., Tabris, N., Matsliah, A., Turner, D.M., Li, J., Ravindranath, S., Papadoyannis, E.S., Normand, E., Deutsch, D.S., Wang, Z.Y., et al. (2021). SLEAP: A deep learning system for multi-animal pose tracking. Nat. Methods 19, 486–495. 10.1038/s41592-022-01426-1.

73. Karashchuk, P., Rupp, K.L., Dickinson, E.S., Walling-Bell, S., Sanders, E., Azim, E., Brunton, B.W., and Tuthill, J.C. (2021). Anipose: A toolkit for robust markerless 3D pose estimation. Cell Reports 36, 109730. 10.1016/j.celrep.2021.109730.

74. Bollu, T., Whitehead, S.C., Prasad, N., Walker, J., Shyamkumar, N., Subramaniam, R., Kardon, B., Cohen, I., and Goldberg, J.H. (2019). Automated home cage training of mice in a hold-still center-out reach task. J Neurophysiol 121, 500–512. 10.1152/jn.00667.2018.

75. Pachitariu, M., Sridhar, S., Pennington, J., and Stringer, C. (2024). Spike sorting with Kilosort4. Nat. Methods 21, 914–921. 10.1038/s41592-024-02232-7.

76. Buccino, A.P., Hurwitz, C.L., Garcia, S., Magland, J., Siegle, J.H., Hurwitz, R., and Hennig, M.H. (2020). SpikeInterface, a unified framework for spike sorting. eLife 9, e61834. 10.7554/elife.61834.

77. Kvitsiani, D., Ranade, S., Hangya, B., Taniguchi, H., Huang, J.Z., and Kepecs, A. (2013). Distinct behavioural and network correlates of two interneuron types in prefrontal cortex. Nature 498, 363–366. 10.1038/nature12176.

78. Park, I.M., Meister, M.L.R., Huk, A.C., and Pillow, J.W. (2014). Encoding and decoding in parietal cortex during sensorimotor decision-making. Nat. Neurosci. 17, 1395–1403. 10.1038/nn.3800.

79. Nadeau, C., and Bengio, Y. (2003). Inference for the Generalization Error. Mach. Learn. 52, 239–281. 10.1023/a:1024068626366.

80. Whishaw, I.Q. (1996). An endpoint, descriptive, and kinematic comparison of skilled reaching in mice (Mus musculus) with rats (Rattus norvegicus). Behav. Brain Res. 78, 101–111. 10.1016/0166-4328(95)00236-7.

81. Mathis, A., Mamidanna, P., Cury, K.M., Abe, T., Murthy, V.N., Mathis, M.W., and Bethge, M. (2018). DeepLabCut: markerless pose estimation of user-defined body parts with deep learning. Nat Neurosci 21, 1281–1289. 10.1038/s41593-018-0209-y.

82. Nath, T., Mathis, A., Chen, A.C., Patel, A., Bethge, M., and Mathis, M.W. (2019). Using DeepLabCut for 3D markerless pose estimation across species and behaviors. Nat Protoc 14, 2152–2176. 10.1038/s41596-019-0176-0.

